# AR-STR: Transformer-amortized DNA mixture analysis enables fast, large-scale mixture-to-mixture search

**DOI:** 10.64898/2026.12.18.775090

**Authors:** Yun-Chien Yeh, Yu-Te Wu, Chien-Chao Tseng

## Abstract

Probabilistic genotyping turns DNA mixtures into likelihood ratios (LRs) for weighing evidence and linking cases. Established MCMC and maximum-likelihood systems are widely adopted, yet their per-profile iterative inference—repeated for every assumed number of contributors over an exponentially growing genotype space—takes hours for a five-person profile, limiting routine database searches of complex mixtures. Here we apply simulation-based amortized inference in AR-STR, an autoregressive Transformer that jointly infers contributor number (2–5), profile parameters and genotypes in one forward pass without sampling to produce a reusable posterior matrix Q. Because this transforms LR calculation into a weighted inner product of stored Q matrices, profiles can be compared across kits without fixing contributor number. Without training on real data, AR-STR matches EuroForMix in discrimination and deconvolution while running up to 40,000-fold faster, and matches STRmix in discrimination; LRs are calibrated under the simulation prior, with real-data departures traceable locus by locus through Q. From peak heights, one GPU processes 5,503 PROVEDIt mixtures and scores 15 million pairs in under 1 min. Real crime-scene databases are far larger and sparse; because the LR is an inner product, Cauchy–Schwarz bounds losslessly prune nearly all pairs, cutting daily CPU searches to ∼2 s and enabling routine case linkage on ordinary hardware.

## Introduction

Probabilistic genotyping (PG) is the accepted framework for analysing forensic short tandem repeat (STR) mixtures^1–3^. PG treats a DNA electropherogram (EPG) as an observation from a generative model, infers the contributor genotypes, mixture proportions and degradation behind it, and weighs competing source hypotheses with the likelihood ratio (LR). STRmix performs this inference for each profile by Markov chain Monte Carlo (MCMC), and EuroForMix by maximum likelihood^2,3^. This inference is becoming more expensive as typing kits add loci^4^, validation studies cover mixtures of up to five people^5,6^ and the number of contributors (NoC) is inferred rather than fixed^7,8^. Maximum likelihood enumerates about *G*^NoC^ joint genotypes at each locus, where *G* is the number of possible genotypes for one person^3,9^, and a five-person MCMC analysis took about half a day on average in one laboratory’s validation^10^. GPUs speed up each step^11^, but each profile still requires iterative fitting to convergence, once for every NoC considered.

Forensic DNA comparison aids criminal investigations by matching crime-scene traces to individuals and linking cases. In daily casework, new case profiles are searched against the database for leads^6,12,13^; a link places one person in two cases. Comparing all stored traces pairwise finds such links in unsolved cases^14–16^. Because mixture-to-mixture LRs require deconvolving each profile first, such comparisons have been confined to selected profiles or results stored over years^16–18^. Deconvolution rests on choices, such as the NoC, that vary between laboratories^19,20^, and many complex mixtures cannot be uploaded^13,17^. Amortized inference moves the per-profile cost into training^21,22^, as in neural posterior estimation (NPE), which learns the posterior from simulated data^23^. Existing amortized methods, however, address only part of what PG requires: posteriors over high-dimensional discrete genotype spaces, LRs and large-scale search^24–26^.

We present AR-STR, an NPE method that trains an autoregressive Transformer by next-token prediction (NTP, as in large language models). AR-STR takes simulated EPGs as input and the genotypes that generated them as ground truth, so no per-profile likelihood is computed and every token is supervised. By the chain rule, the minimizer of the training objective is the genotype posterior under the simulator. At inference, with the target locus placed first, its complete genotype probability table is read out without sampling^27^; these tables form Q (worked example in Extended Data Fig. 1). The common-contributor LR is the inner product of two genotype posteriors weighted by the population prior^14,15,28^. Each profile needs one forward pass with no iteration. Because AR-STR writes out each contributor’s genotype in turn, the cost per locus is about NoC ⋅ *G* rather than *G*^NoC^ (Fig. 1b). That single pass covers NoC 2–5 and several kits in about 0.3 s on one CPU thread.

**Figure 1.**
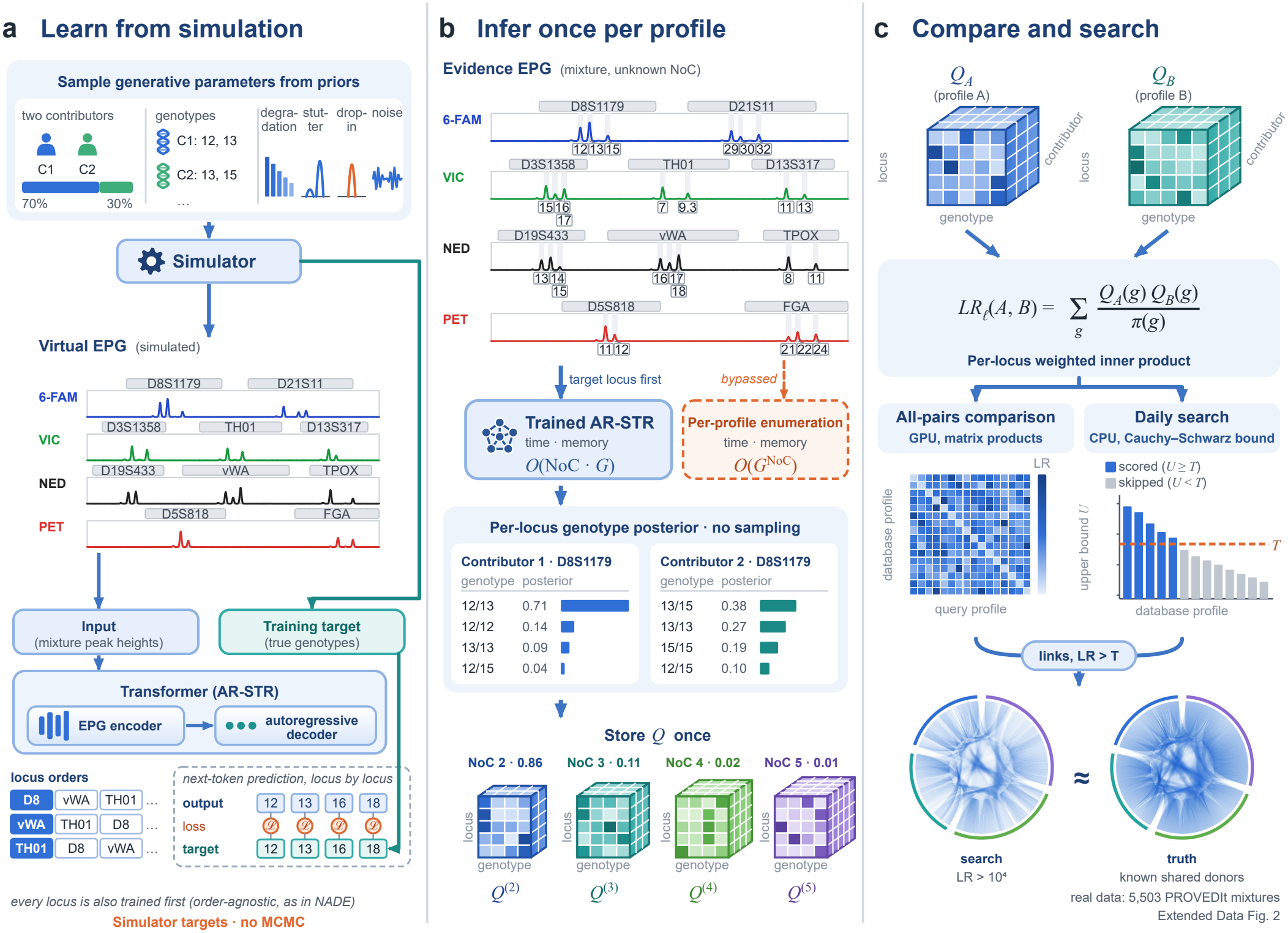
From amortized posterior inference to database search. Read from left to right: inference runs once per profile and its output is stored as Q, and every later comparison only combines two Qs. a, The simulator samples parameters from the prior and generates a virtual EPG together with the true genotypes. The only input to AR-STR is the peak heights; by next-token prediction it outputs each contributor’s allele tokens, locus by locus (C1 shown), and the true genotypes serve as the training target. b, Inference runs once per profile: with the target locus placed first, the genotype posterior of each contributor at that locus is read out directly; the posteriors for NoC 2–5 (locus × genotype × contributor) and the weight of each NoC are stored as Q. The orange dashed lines mark per-profile enumeration, at a cost of *O*(*G*^NoC^), where *G* is the number of genotypes at a locus^9^. c, At each locus, the two Qs are weighted by inverse population frequencies and their inner product is taken, and combining the loci gives the common-contributor LR. For the all-pairs comparison, the GPU computes every pair by batched matrix multiplication, and for a daily search the CPU uses the Cauchy–Schwarz upper bound *U* to losslessly exclude profiles that cannot exceed the threshold *T*. The two chord diagrams at the bottom look alike: on 5,503 real PROVEDIt mixtures, search links (LR > 10⁴) match the known shared contributors (ring colour indicates NoC, as in b; full version in Extended Data Fig. 2); all other profiles and probabilities are illustrative. A worked example is given in Extended Data Fig. 1.

The minimizer of NTP is the posterior under the simulator, and the inner product of two posteriors is the LR. Two things follow. First, if AR-STR has learned the posterior, its LRs should be calibrated under the simulator. An LR has no true value to check against, but a calibrated LR satisfies “the LR of the LR is the LR”^29,30^. Among sharing pairs, for example, the proportion with a reported LR of about 1,000 should be about 1,000 times that among non-sharing pairs, which places such LRs close to the diagonal of a calibration plot^30,31^. On simulated data, they should lie on the diagonal. Any departure on real data then comes from differences between reality and the simulator or the allele frequency table. Because Q is an explicit posterior for each locus and contributor, such departures can be traced locus by locus. Second, an inner product has an upper bound (the Cauchy–Schwarz inequality), so a daily search can use a small index held in memory to exclude profiles that cannot reach the threshold, and an ordinary computer can search a national database without missing a link.

We test these properties on PROVEDIt, the largest public dataset of real mixtures with known donors^32^, because recall, false links and calibration can be measured only where the truth is known. This follows forensic practice, in which developmental validation precedes internal validation in laboratories and casework^2^. We benchmark against STRmix and EuroForMix, systems used in casework and court^1–3,33^. To our knowledge, our all-pairs comparison of 5,503 PROVEDIt mixtures (a quarter of them five-person) is the largest LR-based mixture-to-mixture comparison in the literature; the largest previous study reused 2,334 stored casework deconvolutions, which included five-person mixtures only if one contributor was conditioned on^16^. From peak heights, AR-STR completes 5,503 inferences and 15 million LRs in under 1 min on one GPU (Table 1). Within that minute, per-profile MCMC or maximum-likelihood inference is still far from finishing a single four- or five-person profile (EuroForMix medians: 3.3 min and 3.2 h).

**Table 1.**
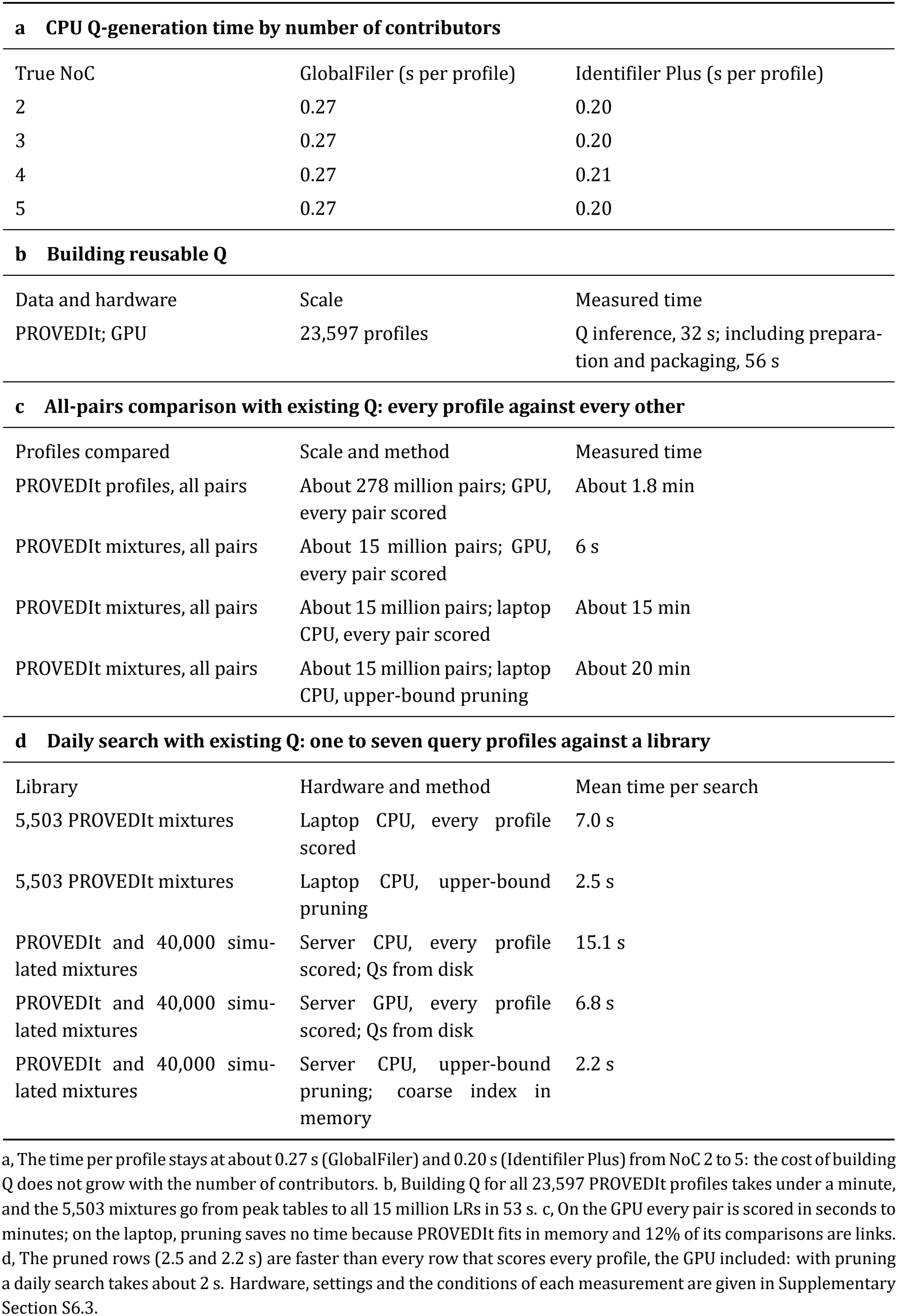
Profile-processing and database-search times of AR-STR.

| **a CPU Q-generation time by number of contributors** |  |  |
| True NoC | GlobalFiler (s per profile) | Identifiler Plus (s per profile) |
|---|---|---|
| 2 | 0.27 | 0.20 |
| 3 | 0.27 | 0.20 |
| 4 | 0.27 | 0.21 |
| 5 | 0.27 | 0.20 |
| **b Building reusable Q** |  |  |
| Data and hardware | Scale | Measured time |
| PROVEDIt; GPU | 23,597 profiles | Q inference, 32 s; including prepara-tion and packaging, 56 s |
| **c All-pairs comparison with existing Q: every profile against every other** |  |  |
| Profiles compared | Scale and method | Measured time |
| PROVEDIt profiles, all pairs | About 278 million pairs; GPU, every pair scored | About 1.8 min |
| PROVEDIt mixtures, all pairs | About 15 million pairs; GPU, every pair scored | 6 s |
| PROVEDIt mixtures, all pairs | About 15 million pairs; laptop CPU, every pair scored | About 15 min |
| PROVEDIt mixtures, all pairs | About 15 million pairs; laptop CPU, upper-bound pruning | About 20 min |
| **d Daily search with existing Q: one to seven query profiles against a library** |  |  |
| Library | Hardware and method | Mean time per search |
| 5,503 PROVEDIt mixtures | Laptop CPU, every profile scored | 7.0 s |
| 5,503 PROVEDIt mixtures | Laptop CPU, upper-bound pruning | 2.5 s |
| PROVEDIt and 40,000 simu-lated mixtures | Server CPU, every profile scored; Qs from disk | 15.1 s |
| PROVEDIt and 40,000 simu-lated mixtures | Server GPU, every profile scored; Qs from disk | 6.8 s |
| PROVEDIt and 40,000 simu-lated mixtures | Server CPU, upper-bound pruning; coarse index in memory | 2.2 s |

a, The time per profile stays at about 0.27 s (GlobalFiler) and 0.20 s (Identifiler Plus) from NoC 2 to 5: the cost of building Q does not grow with the number of contributors. b, Building Q for all 23,597 PROVEDIt profiles takes under a minute, and the 5,503 mixtures go from peak tables to all 15 million LRs in 53 s. c, On the GPU every pair is scored in seconds to minutes; on the laptop, pruning saves no time because PROVEDIt fits in memory and 12% of its comparisons are links. d, The pruned rows (2.5 and 2.2 s) are faster than every row that scores every profile, the GPU included: with pruning a daily search takes about 2 s. Hardware, settings and the conditions of each measurement are given in Supplementary Section S6.3.

## Results

### AR-STR: one inference per profile builds a reusable Q

Training uses simulated EPGs with known genotypes (Fig. 1a; Methods). Given only a mixture’s peak heights, AR-STR predicts each contributor’s two allele tokens per locus by NTP, in order of decreasing mixture proportion, while separate heads estimate the NoC and mixture proportions. NTP factorizes the genotype posterior into conditional probabilities^34^, and the log loss is a strictly proper scoring rule, whose minimizer is the true conditional probability^35^ (Supplementary Section S4.1).

At inference, the target locus is placed first. AR-STR computes the first-allele distribution and, conditioned on each first allele, the second-allele distribution; their product forms that locus’s genotype probability table (Fig. 1b). This table equals the limit of repeated sampling but requires no sampling^36^, and order-agnostic training, as in neural autoregressive distribution estimators (NADE), puts every locus in the first position^27^. The tables for every locus and contributor under NoC 2–5, with the NoC weights, form the Q of each profile; AR-STR needs no NoC annotation and treats single-source profiles and mixtures alike.

With 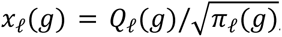, where *π_ℓ_*(*g*) is the population frequency of genotype *g*, the mixture-to-mixture LR at each locus is an inner product of two vectors^14,15^, and a GPU computes all pairs by matrix multiplication (Fig. 1c; Methods).

LRs computed in this way agree with observation on simulated data that satisfy the model assumptions. The training simulator generated a separate set of 3,984 GlobalFiler profiles with NoC 2–5. The mean LR of non-sharing pairs was 0.99, the 95% interval of the LR of the LR in every bin contained the reported value, and the LRs lay close to the diagonal of the calibration plot (Supplementary Section S4.4; Supplementary Fig. S1).

### Reference comparisons: discrimination close to STRmix and rank agreement comparable to EuroForMix

On real profiles, we started with reference-to-mixture comparisons, in which only the mixture side requires inference, to test whether the LRs of AR-STR distinguish known contributors from noncontributors and agree with STRmix in ranking and scale. This LR equals the posterior probability of the reference genotype in Q divided by its population frequency, the Savage–Dickey ratio^37^ (Supplementary Section S4.3), and is a special case of the weighted inner product of two Qs (Fig. 1c). We used the public validation data of Riman et al. (GlobalFiler two- to four-person mixtures compared with the reference profiles of known contributors and noncontributors) and compared AR-STR with the STRmix LRs from that study, both using allele frequencies from the same population and the same coancestry coefficient *F*_ST_ (0.01)^38^. The areas under the curve (AUCs) of AR-STR and STRmix were 0.999 and 0.998 (Fig. 2a,b), and their calibration-insensitive log-likelihood-ratio costs 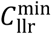 were similar (0.053 and 0.063; Supplementary Section S7.5). The rank correlation between the two systems over contributor comparisons was 0.97 (Fig. 2c,e), comparable to the 0.98 between EuroForMix and STRmix. Differences in scale were larger, with the two systems within 10-fold in 55% of comparisons against 73% for EuroForMix and STRmix (Fig. 2c,e; Supplementary Section S7.5).

**Figure 2.**
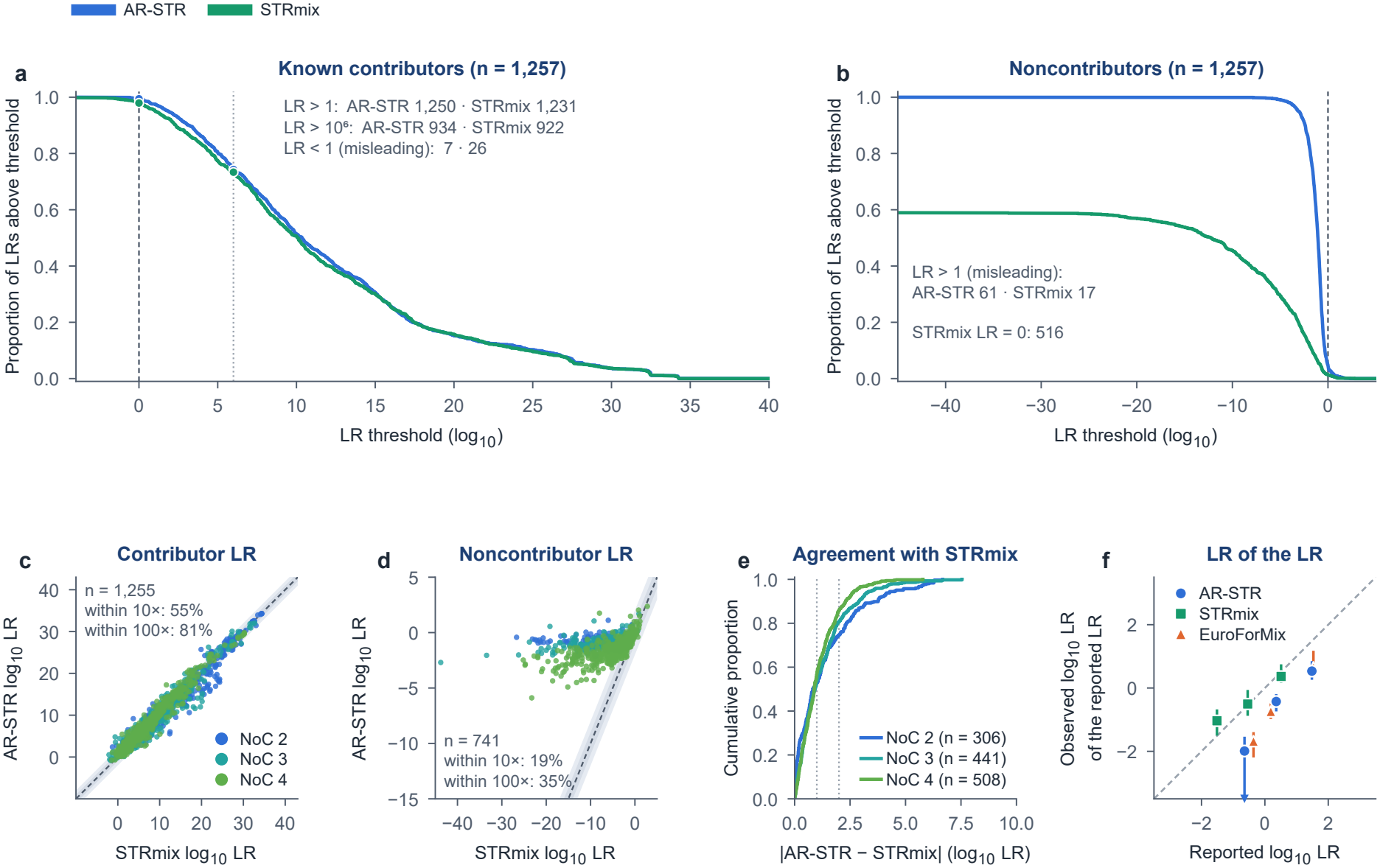
LR performance in reference-to-mixture comparisons. a,b, The curves overlap for contributors (a) and separate for noncontributors (b): AR-STR finds contributors like STRmix, but STRmix excludes noncontributors more strongly. Tippett plots, 1,257 comparisons each; the y axis shows the proportion of LRs exceeding the threshold on the x axis, the text lists the counts at each threshold, the dashed line marks LR = 1 and the dotted line LR = 10⁶. c,d, Points follow the diagonal in c and lie above it in d: the two systems agree on contributors, and AR-STR’s noncontributor LRs stay nearer 1. Paired log₁₀LR of the two systems; the dashed line marks equal values, the dark and light bands mark differences within 10-fold and 100-fold, and point colour indicates NoC; the y axis of d covers only the range of AR-STR values and is scaled differently from the x axis. e, The curves rise steeply: 81% of contributor LRs lie within 100-fold of STRmix. Cumulative distribution of the absolute difference between the two systems in contributor comparisons; dotted lines mark 10-fold and 100-fold. f, Green squares sit on the diagonal and the blue and orange points fall below it at weak LRs: AR-STR and EuroForMix overstate weak evidence about tenfold. LR of the LR for the three systems on the same comparisons, binned and drawn as in Fig. 5, with EuroForMix values also from Riman et al. STRmix results are taken from the public data of Riman et al.^38^.

AR-STR gave LR < 1 to known contributors less often and LR > 1 to noncontributors more often, and STRmix excluded noncontributors more strongly (Fig. 2a,b,d). Given the true NoC, the median log₁₀LR of noncontributors fell from −1.05 to −6.75 (Supplementary Section S7.5), so most of this gap comes from integrating over the NoC. Under hypotheses with too many contributors, extra positions carry almost no signal and give a factor of about 1 for any reference, lifting the otherwise tiny noncontributor LRs in the NoC average.

### Mixture deconvolution: posterior probabilities match outcomes, with accuracy comparable to EuroForMix

The Q from one AR-STR inference is each contributor’s per-locus genotype posterior (the deconvolution) and the basis of the Slooten LR formula^14^. Testing deconvolution therefore tests whether the learned posterior is accurate on real profiles (Fig. 3a). We evaluated whether the most probable genotype is correct and whether nominal 90% candidate sets contain the true genotype about 90% of the time^39,40^.

**Figure 3.**
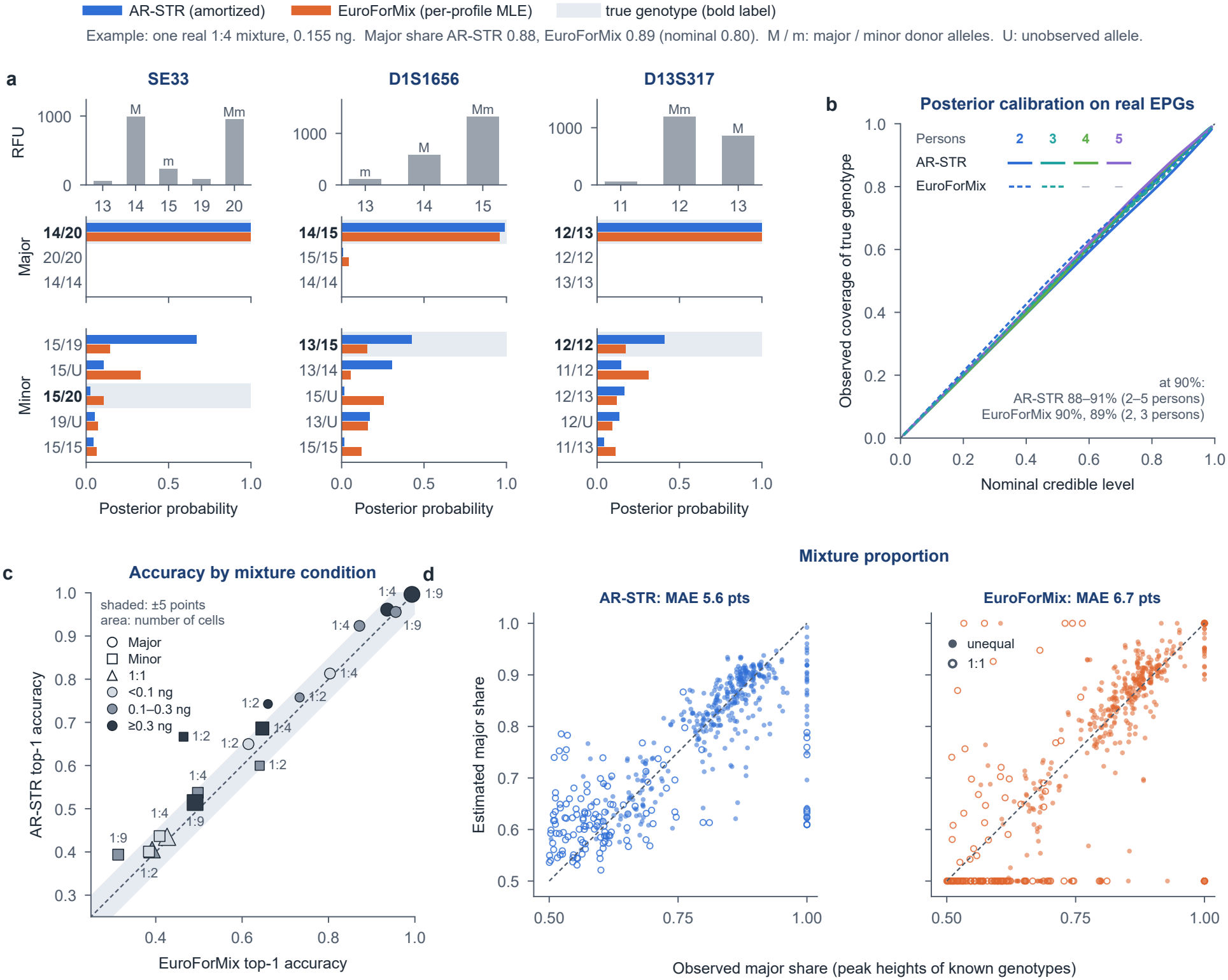
Deconvolution and mixture proportions on real mixture profiles. Panels a, c and d use the 526 PROVEDIt two-person GlobalFiler profiles (515 in d; Supplementary Section S8.1); each system was given the true NoC. a, Both systems are confident and correct about the major contributor and spread probability over several genotypes for the faint minor contributor. The three loci at which the EuroForMix posterior for the minor contributor is most dispersed, in a 1:4 mixture (0.155 ng): the top row shows peak heights, with M and m marking the alleles of the major and minor contributors; below are the posterior probabilities that the two systems assign to each candidate genotype, with the true genotype in bold on a grey background, and U denotes an unobserved allele. b, The curves lie on the diagonal: a 90% candidate set contains the true genotype about 90% of the time, even when the top genotype is often wrong. Expected coverage of the true genotype at each nominal credible level; solid lines show AR-STR for two to five persons, dashed lines show EuroForMix for two and three persons, and colour indicates the number of persons. c, Most points lie in the grey ±5-percentage-point band: AR-STR is about as accurate as EuroForMix. Point area increases with the number of cells (Supplementary Section S8.2). d, Both clouds follow the dashed line: both systems recover the major contributor’s share (mean error 5.6 and 6.7 percentage points). Estimated versus actual major-contributor share (computed from known genotypes and peak heights); open markers are 1:1 mixtures; the column at 1.00 on the x axis and the row of EuroForMix estimates at 0.50 are explained in Supplementary Section S8.2.

The data were PROVEDIt GlobalFiler mixtures, 526 two-person and about 500 each of three-, four- and five-person mixtures^32^. EuroForMix was compared on two- and three-person mixtures only, because one five-person fit takes a median of 3.2 h (Supplementary Section S6.2). Both systems used the same peak tables, true NoC and allele frequency table, without conditioning on known genotypes (Supplementary Section S8.1).

Deconvolution accuracy was similar for major contributors, and for minor contributors AR-STR and EuroForMix reached about 53% and 49%. Across 18 groups defined by role, mixture proportion and DNA amount, they differed by less than 5 percentage points in 14 (Fig. 3c), and the mean absolute error of the mixture proportions was 5.6 percentage points for AR-STR and 6.7 for EuroForMix (Fig. 3d; Supplementary Section S8.2). As the NoC rose from two to five, the accuracy of AR-STR fell from about 64% to about 26%. The probability that AR-STR assigned to the most probable genotype nevertheless matched how often it was correct, 65% versus 64% on average for two persons and both about 26% for five. The nominal 90% sets covered about 90% of true genotypes for two to five persons, with 88% for AR-STR and 90% for EuroForMix in two-person mixtures (Fig. 3b).

### PROVEDIt all-pairs comparison: recovery across kits and contributor numbers, with cost independent of NoC

We tested mixture-to-mixture search on all pairs of 5,503 two- to five-person mixtures from PROVEDIt. The profiles come from four kits (Methods), and about 19% of the 15 million pairs share at least one contributor. Sorted by NoC and donor set, the LRs and the true common-contributor relationships form an approximately symmetric block structure (Fig. 4a). When each profile queries all others, the top-ranked result shares a contributor for 99.7% of queries, and for 98.0% excluding the same donor set. At LR > 10⁴, recall is 0.59 and precision 0.99, whereas pairs sharing exactly one contributor have a recall of only 0.31 (Fig. 4b,c; Supplementary Section S7.1). Of the true links, 70% connect profiles with different true NoC, with recall 0.55 against 0.67 for the same NoC (Fig. 4b). Cross-kit pairs, using only shared loci, have recall 0.58 against 0.60 for same-kit pairs (Extended Data Fig. 2), so for locus configurations covered by training, old and new evidence can be searched together after a change of kit.

**Figure 4.**
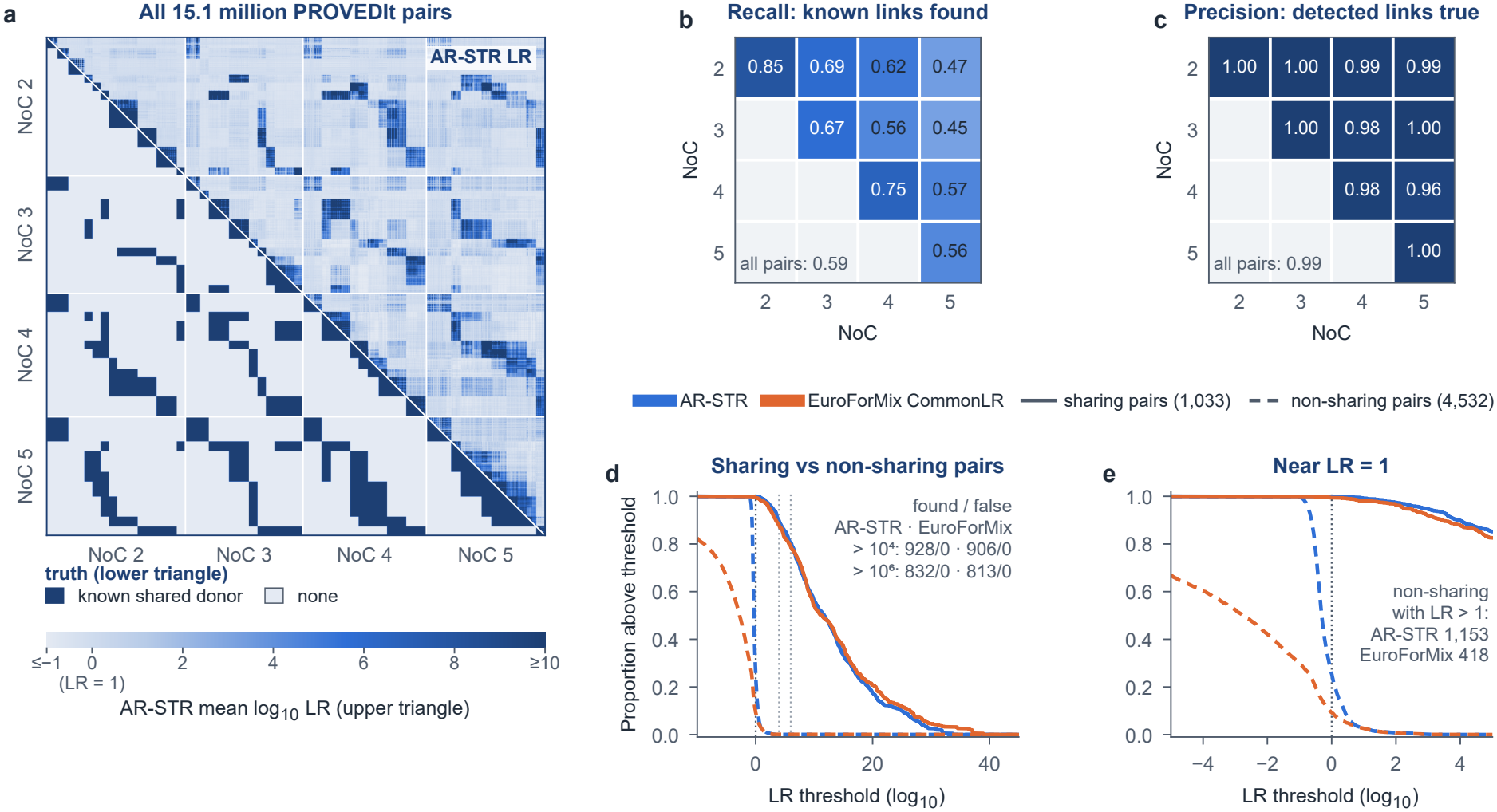
Mixture-to-mixture search. a, The upper triangle mirrors the lower one: high LRs fall on pairs that truly share a contributor. All 15,138,753 pairs of the 5,503 PROVEDIt mixture profiles, sorted by NoC and donor set; the upper triangle shows the AR-STR mean log₁₀LR (colour bar), and dark cells in the lower triangle mark pairs known to share at least one contributor. b,c, Panel b is lightest for five-person mixtures and values in panel c are near 1 everywhere: those links are hardest to find, and found links are almost always true. Recall (the fraction of true links that are found) and precision (the fraction of found links that are true) for each NoC pair, at a threshold of LR > 10⁴. d,e, The solid curves overlap: AR-STR finds sharing pairs as well as EuroForMix. Its dashed curve is higher near LR = 1, yet no non-sharing pair exceeds 10⁴. Tippett plots on the same 106 profiles and 5,565 pairs; solid lines, the 1,033 sharing pairs; dashed lines, the 4,532 non-sharing pairs; e enlarges the region around LR = 1; dotted lines mark LR = 1, 10⁴ and 10⁶. AR-STR integrates over NoC 2–5; EuroForMix uses the true NoC. The all-pairs chord diagram is shown in Extended Data Fig. 2.

CommonLR in EuroForMix 4.2.5 follows the same formula^14^. On a separate random sample of 106 two- and three-person mixtures, with EuroForMix given the true NoC and AR-STR integrating over NoC 2–5, the AUCs are 0.998 and 0.999, and at LR > 10⁴ both recover about 90% of sharing pairs with no false links, that is, non-sharing pairs above the threshold (Fig. 4d,e). About a quarter of non-sharing pairs have LR > 1 with AR-STR against about a tenth with EuroForMix, a difference arising from integration over NoC (Supplementary Section S7.4).

This comparison is feasible because each profile needs one forward pass covering NoC 2–5 and each pair only the weighted inner product of two Qs. On the same GlobalFiler profiles and identical CPUs, the median single-threaded time for one EuroForMix fit rises from 0.5 s, 2.7 s and 3.3 min for two to four persons to 3.2 h for five, even without modelling degradation or stutter, and memory reaches 14 GB. Applied to the 5,503 PROVEDIt mixtures, these medians give an estimated 178 days on one CPU thread; five-person mixtures take almost all of it. By contrast, AR-STR’s per-profile inference time (at most 0.3 s) and peak memory (about 0.7 GB) do not increase with the true NoC (Table 1a; Supplementary Section S6.2), so AR-STR’s speed advantage grows from about 1.6-fold for two-person to about 40,000-fold for five-person mixtures (Supplementary Table S9). On a single GPU, AR-STR computes all 15 million LRs in Fig. 4a directly from peak heights in under 1 min (Table 1), whereas prior comparisons relied on deconvolutions accumulated from routine casework^16^.

### LR calibration: similar to EuroForMix in reference comparisons, while all-pairs inflation stems from population mismatch

Fig. 5 shows the calibration plot introduced above^30^. Its vertical axis is the LR of the LR, the LR that the data in each bin support^29–31^, and a point below the diagonal means the reported value overstates the evidence. This check is stricter than the 1/T check (Turing’s rule: the proportion of non-sharing pairs with LR > T should not exceed 1/T)^41,42^, because a system that always reports LRs that are too small also passes it.

**Figure 5.**
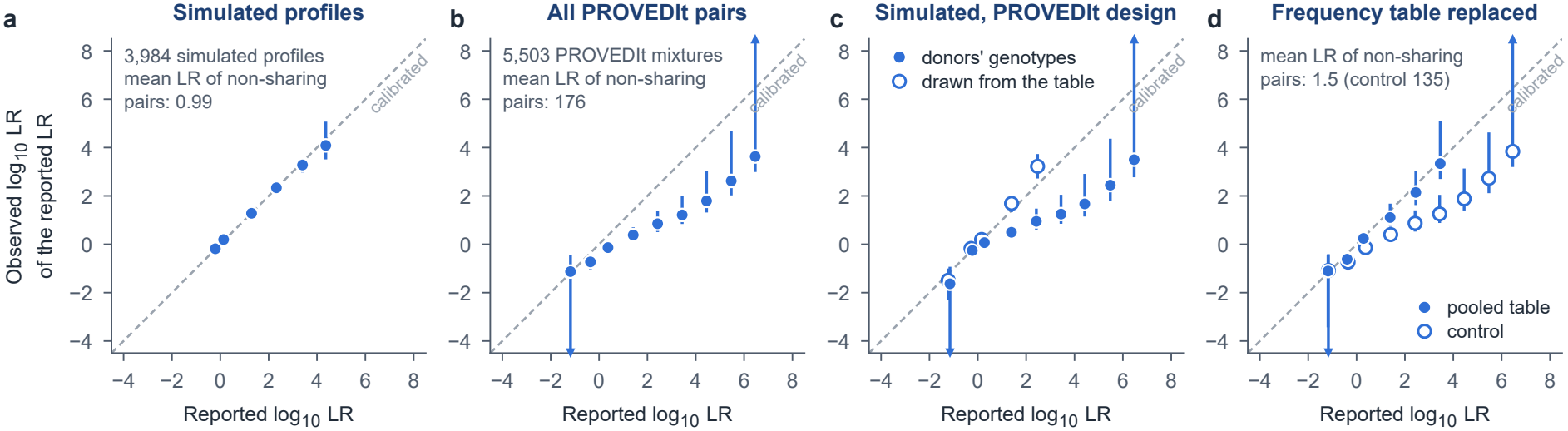
Validity of the LR (LR of the LR). Points on the dashed diagonal mean the reported LR is as large as the data support; points below it mean it is too large. Each point is one bin of reported log₁₀LR: the horizontal axis is the mean reported value in the bin, and the vertical axis is the ratio of the probabilities that truly related and truly unrelated comparisons fall into the bin; error bars are 95% intervals, and an open end of an interval is drawn as a triangle at the edge (Methods). All panels show AR-STR, pairs sharing exactly one contributor versus non-sharing pairs. a, Points sit on the diagonal: on simulated profiles the LRs are calibrated. 3,984 profiles from the training simulator (Supplementary Fig. S1). b, Points fall further below the diagonal as the LR rises: on PROVEDIt the LRs are too large. All pairs of the 5,503 PROVEDIt mixture profiles, with donor-set pairs weighted equally. c, Filled points fall below and open points stay on the diagonal: the donors’ real genotypes alone reproduce the overstatement. Semi-synthetic data whose peaks were generated by the training simulator with the PROVEDIt design of b, computed as in b: filled symbols, the donors’ true genotypes; open symbols, genotypes drawn instead from the frequency table; in the draw shown, no open-symbol non-sharing pair exceeds 10³, so higher bins cannot be computed. d, Filled points return to the diagonal and the open control stays below: replacing the frequency table removes the overstatement; more training does not. As in b after further training: filled symbols, with the pooled table of the four NIST 1036 populations in the simulator and the LR; open symbols, the control with the Caucasian table. Analysis details and robustness checks are given in Supplementary Sections S4.4, S7.2 and S7.6.

In reference-to-mixture comparisons, all three systems pass the 1/T check (Supplementary Section S7.1). STRmix lies close to the diagonal, whereas AR-STR is similar to EuroForMix, both overstating the LR by about one order of magnitude at the weak-evidence end (Fig. 2f). In the PROVEDIt all-pairs comparison, AR-STR’s overstatement grows with the reported value, to about two to three orders of magnitude for 10³ to 10⁶ (Fig. 5b). The mean LR of non-sharing pairs is 176 against the expected 1, and false links with LR > 10⁴ number about 19 times the 1/T bound (Extended Data Fig. 3a). Most of this inflation is not unique to AR-STR. Bright et al. found a mean of 291 on PROVEDIt with STRmix deconvolutions and a Caucasian table^15^. On the same peak and frequency tables, EuroForMix gives similar LRs for most pairs and LRs about three orders of magnitude lower only for the highest-LR pairs between one set of equal-share four-person mixtures and three-person mixtures (Supplementary Section S7.2.5).

This inflation can be traced. On simulated data AR-STR’s LRs are calibrated (Fig. 5a), and the false links expected in each NoC pair follow from the LRs of its sharing pairs. Semi-synthetic data therefore keep the donor set, nominal ratio, kit and analytical threshold (AT) of each PROVEDIt profile; peaks come from the training simulator and only the genotypes change. With genotypes drawn from the frequency table 20 times, false links were no more than about 3 times the prediction in every NoC pair. With the donors’ true genotypes, the PROVEDIt inflation reappeared, about 2 to 4 orders of magnitude above the prediction for NoC pairs with four- or five-person mixtures (Fig. 5c; Supplementary Fig. S3). The peak model is the same and only the genotypes differ. Our frequency table comes from 361 US Caucasians, and only 9 of the 31 donors best match them among the four National Institute of Standards and Technology (NIST) 1036 populations. Read locus by locus with Q, the highest-LR false link owes about two orders of magnitude to an FGA 28 homozygote, whose allele is absent among the 361 but not rare among African Americans (Supplementary Section S7.2.4). These lines of evidence point to one source, a population mismatch between the frequency table and the donors.

The explanation is testable. If the table is the cause, replacing it with one that better represents the donors should remove the deviation, whereas more training alone should not. The table enters both the LR and the simulator, so we replaced it in both with the pooled table of the four NIST 1036 populations and continued training, with the Caucasian table as control. The mean LR of non-sharing pairs fell from 176 to 1.5, false links with LR > 10⁶ from 211 to 0, and all computable bins (below 10⁴; Fig. 5d) returned to the diagonal within their 95% intervals. At LR > 10⁴, only the three-versus-four NoC pair still exceeded the prediction. The control was almost unchanged (mean LR 135; 127 false links with LR > 10⁶; Supplementary Section S7.2.6). Fewer true links exceeded 10⁴ (recall 0.59 to 0.49), whereas discrimination improved (AUC 0.941 to 0.958). In these data, the inflation comes almost entirely from the population mismatch. A table underestimating donors’ allele frequencies inflates the LRs computed with it, and AR-STR may also give inflated posteriors for such genotypes, which hardly appear in training (Supplementary Sections S7.2.3–S7.2.4).

### Lossless Cauchy–Schwarz pruning scales daily search to national databases

Scaling daily search to the US national database (CODIS, about 1.4 million crime-scene profiles^43^) begins with making every mixture searchable. Currently, mixtures often enter databases only after one-by-one deconvolution, manually or with PG software; the Combined DNA Index System (CODIS) forensic index holds single-source or fully deduced profiles^16,44^. Mapping every profile into a uniform Q preserves full genotype uncertainty, enabling direct comparison without manual NoC selection or genotype deduction. Amortization removes the speed bottleneck of computing Q, yet daily searches must still scan every stored Q. Real databases are sparse: almost no pairs of profiles share a contributor (under one in 10,000 crime-scene pairs in two national databases^45,46^, against one pair in five in PROVEDIt). A calibrated LR exceeds a threshold *T* for at most a fraction 1/*T* of unrelated pairs, so nearly every pair falls below *T*. Because the LR is a weighted inner product of Qs, the Cauchy–Schwarz inequality bounds it using each Q’s few largest coordinates and remainder norm, without reading the full Q. Skipping pairs bounded below *T* and fully scoring the rest misses no qualifying link (Methods; Supplementary Section S5).

On PROVEDIt, pruning returned the same links as unpruned search, scoring 12.5% of comparisons and excluding 99.7% of those below LR 10⁴ (2.5 against 7.0 s per daily search on a laptop). A sparse database is a dense one diluted with unrelated profiles, its links intact. We therefore diluted PROVEDIt with 40,000 unrelated simulated mixtures of two to five contributors, the range PG interprets. A loose bound would have scored them; only 48 of 6.2 million comparisons with them were scored, and a daily search took 2.2 s on a CPU against 15.1 s (CPU) and 6.8 s (GPU) unpruned (Table 1d). The bound also removes the memory limit: at CODIS scale, full Qs take about 420 GB, whereas the coarse index, about 20 GB, fits in an ordinary workstation or a 32 GB GPU.

## Discussion

AR-STR produces reusable genotype posteriors in under a second per profile, so accumulated mixtures can be searched repeatedly without reducing them to single genotypes.

Ryan et al. represented profiles as genotype probability matrices, computed common-contributor LRs as inner products and proposed database search, with matrices from expert interpretation or per-profile models covering one or two contributors of interest^28^. AR-STR’s Q is the matrix in this inner product, obtained in one forward pass by amortized inference through autoregressive NTP and covering all contributors and NoC 2–5.

Among the available systems (Extended Data Table 1), DBLR computes mixture-to-mixture LRs from STRmix deconvolutions, and Bright et al. tested such LRs on PROVEDIt against Turing’s lemma^15^, as our all-pairs test does. AR-STR, by contrast, infers once per profile and computes all pairs by matrix multiplication, both operations that GPU hardware is optimized for.

The LR uses an estimated posterior, so agreement with per-profile systems is confirmed on validation data, not guaranteed by construction. Real-world casework has no such truth, so it comes after laboratory validation^15,16^. After fine-tuning on a few hundred laboratory profiles, the simulation-trained deepNoC reached the same accuracy in that laboratory^47^. Replacing the frequency table needs about one hour of continued training on one GPU (Supplementary Section S7.2.6). With NoC 2–5 integrated, noncontributor LRs are not very small, so a specified NoC can be used when exclusion is needed. Q has biases of known direction for single low-peak homozygotes and rare alleles, and 37 donor sets cannot characterize the extreme tail (Supplementary Sections S4.1, S7.1, S7.2.4, S8.3 and S8.4; Supplementary Table S26). The table swap needs confirmation on donors not used for diagnosis. The mixture-to-mixture LR considers one common contributor, and mixtures of more than five people are interpreted with at most five. Future work includes retraining with frequency tables that cover the populations in the evidence, systematic locus-by-locus interpretation of false links with Q, conditioning on known contributors, prospective follow-up of new links and evaluation of pruned daily searches on an operational database.

AR-STR starts from the definition of the LR, which compares the probabilities of the same evidence under two hypotheses built on one generative model of EPG signals. We implement this model as a simulator and train an autoregressive Transformer on its data to predict each allele’s conditional probability in turn from the evidence, amortizing per-profile inference into one training run. Mixture-to-mixture LRs agree with observation on simulated data and are inflated on PROVEDIt, and the inflation falls substantially with a table that better represents the donors. These LRs are currently used for ranking and investigative leads. The result is full-database LR search that retains genotype uncertainty.

## Methods

AR-STR takes as input the peak heights of a DNA mixture at all loci and outputs the posterior distribution of each contributor’s allele tokens, together with estimates of the NoC and mixture proportions. During training, the mixtures and the true contributor genotypes both come from the simulator; the genotypes are the training target and are never an input at inference.

The main symbols and abbreviations are listed in Supplementary Section S1.

### Simulated data and generative model

AR-STR is trained only on simulated profiles, so to supervise posterior learning the simulator must generate both the observed profile and the genotypes, mixture proportions and signal parameters that produced it. We reimplemented and extended the EuroForMix data-generation function genDataset^3^ in PyTorch to generate mixture EPGs together with their generating ground truth. The simulator combines population genotypes, mixture proportions, fragment-length-dependent degradation, stochastic peak heights, stutter, drop-in and replicate measurements, following established mechanisms of STR signal modelling^48–50^. It uses the allele coordinates, fragment lengths and fixed population frequencies of 21 autosomal STR loci.

For all PROVEDIt analyses in this paper, the model uses allele frequencies estimated from 361 US Caucasians in the National Institute of Standards and Technology (NIST) 1036 dataset (2017 revision)^51,52^, the same population that Riman et al. used when analysing the same data^38^. Alleles listed in the kit’s allele table but absent from the frequency table, together with the 13 alleles recorded in the NIST table as 2.5 × 10^−6^ (that is, not observed among the 361 individuals), receive a combined frequency of 5/(2*N*) per locus (*N* = 361), divided equally among them, after which the frequencies of the whole locus are normalized. This differs from the second National Research Council report (NRC II) convention of using 5/(2*N*) as the minimum frequency of each allele^53^, so rare alleles receive smaller frequencies (Supplementary Section S7.2.5). The AR-STR prior must cover every allele listed for the kit; if each unobserved allele were given 5/(2*N*), the 52 unobserved alleles at FGA would together account for about a quarter of the frequency at that locus.

Each contributor’s two alleles at each locus are drawn from the population frequencies, loci are sampled independently, and the population-structure parameter is fixed at zero. Training covers declared numbers of contributors *n* ∈ {2, 3, 4, 5} (the number assumed by the model, not necessarily the number visible in the profile).

At a fixed declared NoC, the sampling of mixture proportions covers balanced and imbalanced mixtures as well as scenarios in which some contributors have almost no visible signal. Contributors are sorted by decreasing mixture proportion over the whole profile, so that the same position *s* refers to the same contributor at every locus.

The mean peak-height scale *μ* is drawn from a log-uniform distribution and the degradation parameter *β* from a uniform distribution. For an allele with fragment length bp*_ℓa_*, the dosage is scaled^3,54^ by 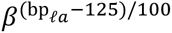. If contributor *s* at locus *ℓ* carries allele *a* with copy number *d_sℓa_*, its expected height before stutter transfer is

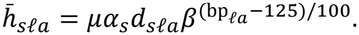

In each replicate, the non-zero allele components are drawn independently as

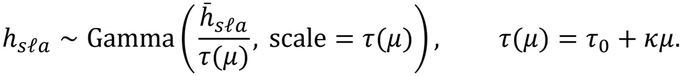

Hence, before stutter transfer, 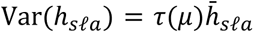. All sampling ranges and the values of *τ*_0_ and *κ* are listed in Supplementary Table S27.

A backward stutter proportion *ξ*_−_ and a forward proportion *ξ*_+_ are drawn for each profile and shared by all of its loci. Fractions *ξ*_−_ and *ξ*_+_ of each sampled peak height are transferred to the coordinates one repeat away, the remainder stays at the original coordinate, and the signals of the contributors are then superimposed (the backward stutter of 12 microvariant alleles is an exception; see Supplementary Section S2). This transfer preserves the dependence between a parent peak and its stutter that arises from a single shared peak-height draw. Transfer targets are specified by the kit coordinate table; targets absent from that table are excluded from the output.

Drop-in is also added independently for each locus and replicate. After all components are summed, peak heights are rounded, and the profile’s AT then determines what is observed. The AT is drawn for each profile uniformly from integer values of 10–100 relative fluorescence units (RFU) and is given to the model as an input. For half of the profiles, the stutter filtering of analysis software is also simulated: peaks one repeat away from a parent peak and below a certain proportion of it are removed, with the proportion drawn separately for each locus of each profile. Valid coordinates below the AT are represented as censored observations; that is, the peak height at such a coordinate is known to be below the AT, but its exact value is not. The generated pool retains three independent replicates, and during training the first one, two or three of them are selected at random for each sample. Full sampling settings are given in Supplementary Section S2, and the generation algorithm in Supplementary Algorithm S1.

The range covered by the simulator is the model’s domain of applicability. The model for the PROVEDIt analyses was trained on two locus configurations, GF21 (the 21 autosomal STR loci of GlobalFiler) and IDPlus15 (the 15 of Identifiler Plus), with declared NoC of 2–5, mean peak-height scales of 20– 5,000 RFU and ATs of 10–100 RFU (Supplementary Table S27). The PowerPlex 16 HS configuration, which lacks two loci, was not included in training. The simulator shares stutter proportions across loci, generates only backward and forward stutter one repeat away, and does not simulate pull-up, signal saturation or differences in amplification efficiency between loci; such effects must be removed before input. Degradation is simulated with GlobalFiler fragment lengths, and the Identifiler Plus configuration uses the same lengths.

### Evidence representation and network architecture

The network consists of a shared evidence encoder with an autoregressive genotype decoder and parameter prediction heads on top of it. Observations are arranged into a dense tensor indexed by locus, allele coordinate and replicate, with masks marking valid measurement positions, observed peaks and unmeasured loci. The evidence encoder takes peak height, relative height, allele population frequency and the profile’s AT as input features, and applies Transformer attention separately within and across loci^55^. Peaks whose alleles are not in the allele table keep their coordinates and heights as model inputs but are excluded from the genotype output (Supplementary Section S3).

Each contributor’s genotype sequence uses two allele tokens per locus, with the training ground truth sorted by increasing local allele index. A token’s role specifies the locus and whether it is the first or second allele; the input also includes representations of the position and of the preceding token. A single decoder handles all contributor positions, with the conditioning specified through a NoC embedding, a contributor-position embedding and a global parameter context. The evidence encoder uses bidirectional attention, and the genotype prefix uses a causal mask.

The logit of a candidate allele is the sum of a scaled inner product between the decoder hidden state and an evidence-conditioned candidate representation, a candidate bias, and a non-learned prior term determined by the population frequencies. The prior terms of the first and second allele tokens sum to exactly the Hardy–Weinberg log prior of the genotype (Supplementary Section S3). A NoC classification head outputs four logits from the global evidence representation, corresponding to *n* ∈ {2, 3, 4, 5}. A separate parameter head outputs the mixture proportions (a softmax after NoC masking) and the transformed coordinates of *μ*, *τ*, *β*, *ξ*_−_, *ξ*_+_. These point predictions enter the decoder context of each contributor position. Network sizes and the transformations of the continuous parameters are given in Supplementary Section S3.

### Autoregressive training

Training teaches the model to give posterior probabilities for each contributor’s genotype sequence. Because the database readout requires the conditional distribution with any locus placed first, training supervises several locus orders simultaneously. For contributor *s*, ordered by mixture proportion, and locus order *o*, the model learns the conditional probability of the genotype sequence by teacher forcing:

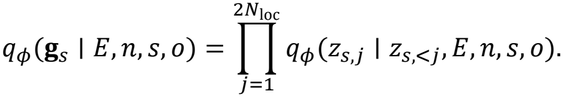

Following the order-agnostic training of NADE^27^, each step uses several complete locus orders: forward, reverse, and random permutations updated at every training step. For 15-locus kits, measured loci are placed in the prefix and unmeasured loci after them, and only measured tokens are scored. In addition, each measured locus is placed first on its own, and the negative log-likelihoods of the first allele and of the second allele conditional on the true first allele are computed, directly supervising the locus-first readout used at inference.

The total loss is

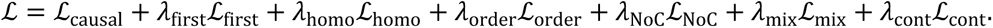

ℒ_causal_ is the negative log-likelihood (NLL), normalized by the number of measured tokens and averaged over samples, contributors and orders. ℒ_first_ is the mean of the two allele NLLs with each locus placed first. ℒ_homo_ is the binary cross-entropy between the predicted probability that the second allele equals the first and whether the true genotype is a homozygote. ℒ_order_ is the variance, across orders, of the overall NLL of the same sample, normalized by the numbers of contributors and tokens. NoC prediction is trained with classification cross-entropy, mixture proportions with the cross-entropy between true and predicted proportions, and the five continuous parameters with mean squared error (MSE) in transformed coordinates (ℒ_cont_). The weights *λ* are given in Supplementary Table S27. Except for ℒ_order_, each term is minimized by its own inference target: ℒ_first_, ℒ_homo_ and the NoC cross-entropy are strictly proper scoring rules that evaluate, respectively, the marginals of the same conditional distribution, the homozygote event and the NoC posterior, and the losses for mixture proportions and continuous parameters are minimized by the posterior mean. ℒ_order_ is zero under the true posterior, because the joint probability does not depend on the locus order. Hence, given sufficient model capacity, these terms do not change the minimizer for the genotype posterior, and the weights affect only the training of a finite model.

The training procedure is given in Algorithm 1; the training pools, data augmentation, optimization and model selection are described in Supplementary Section S3, with values in Supplementary Table S27. The model for the PROVEDIt analyses was trained for 32,000 steps with a training pool of 16,384 profiles per NoC, taking about 7.3 h on one NVIDIA RTX 4090 (the same GPU was simultaneously training the other three models of the learning curve). The training scale was set from learning curves on simulated validation data (Supplementary Section S3).

#### Algorithm 1

Conditional autoregressive training: order-agnostic NTP and locus-first supervision

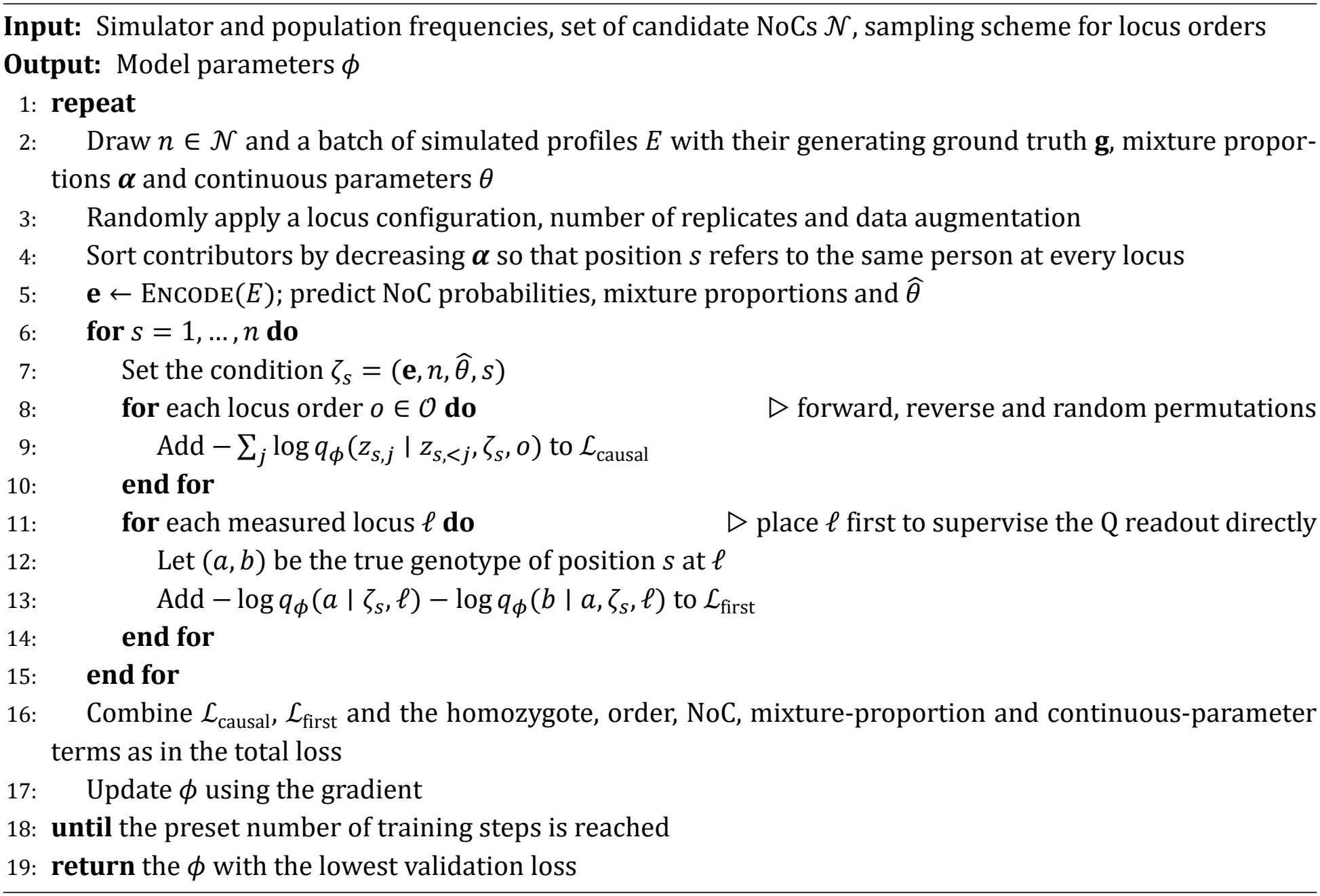

### Locus-first readout of Q

Q is the posterior representation stored for each profile, and all subsequent comparisons read only Q (Algorithm 2). For a profile *E*, the evidence is encoded once and the NoC probabilities *w_X_*(*n*) are stored. For each *n* and each of its positions *s* = 1, …, *n*, the target locus *ℓ* is placed first in the sequence, the first-allele distribution *p*_1_(*a*) is computed, and then, for each supported *a*, *p*_2_(*b* ∣ *a*) is computed. The ordered probabilities are *p*_12_(*a*, *b*) = *p*_1_(*a*)*p*_2_(*b* ∣ *a*). The probabilities of unordered genotypes are obtained as

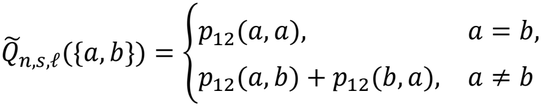

and then normalized over the support of the locus to give *Q_n_*_,*s*,_*_ℓ_*. The output table of each contributor position has size ∑*_ℓ_ A_ℓ_*(*A_ℓ_* + 1)/2, where *A_ℓ_* is the number of supported alleles. With the tables of all loci concatenated, the Q of a profile is a matrix with one row per contributor position (14 rows for NoC 2–5) and one column per genotype of each locus. The ordered readout contains 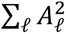 probability values. All conditional evaluations share the evidence encoding. Q is indexed by NoC, contributor position, locus and unordered genotype, and is stored together with the NoC weights, the measured-locus mask, the allele labels and the model version. A single-source evidence profile is treated as a mixture in which the remaining contributors have almost no signal and, like any other profile, is inferred at NoC 2–5 and combined according to the NoC weights; a known reference profile, in contrast, is not inferred but entered directly as a point mass (see “Common-contributor hypotheses and LR computation”). The computational costs (time and memory) of building Q and of searching are given in Supplementary Section S6 and Supplementary Table S8.

For a fixed complete order, the autoregressive decoder defines a joint sequence distribution; the database readout instead uses the conditional distributions with each locus placed first and then pairs profiles through the cross-locus factorization made explicit below. The consistency between different orders is assessed on the validation set.

#### Algorithm 2

Locus-first construction of Q

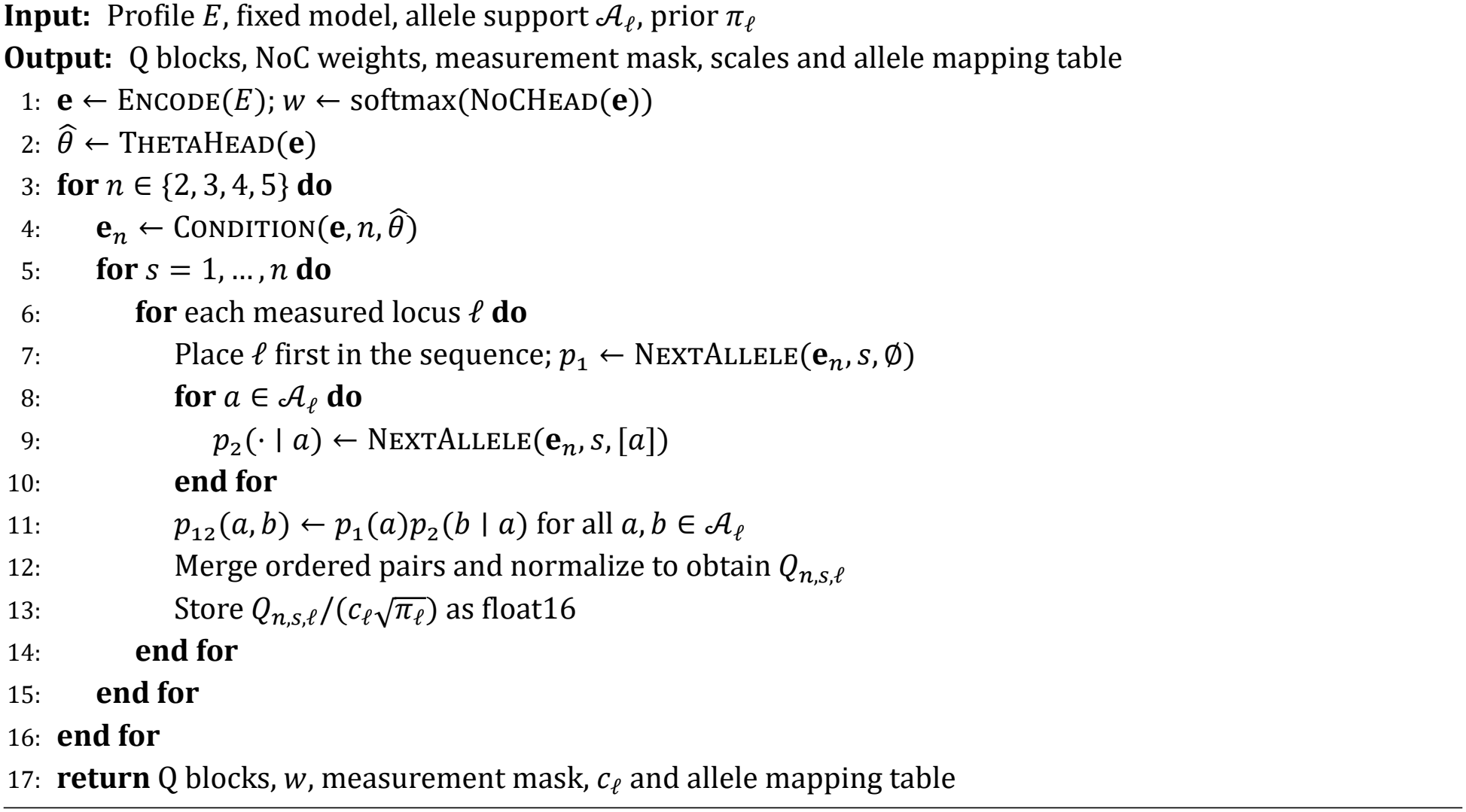

### Inference conditions and priors

The AR-STR posterior is conditioned on four kinds of known quantity: the peaks of the profile (coordinates and heights), the profile’s analytical threshold, the measured loci and the population frequency table. All other unknowns are integrated out under the simulator’s sampling distribution, which is the model’s prior: the number of contributors is uniform over 2–5 (each NoC is sampled in turn during training); mean peak height, degradation, mixture proportions and stutter proportions are drawn as specified in Supplementary Table S27; and whether the input has been stutter-filtered is not given to the model and is integrated out with equal probability for each case. The prior on mixture proportions includes scenarios in which some contributors have almost no signal, so the number of contributors here is the declared number, not the number visible in the profile. The analytical threshold is a condition rather than an unknown: during training it is drawn at random from 10–100 RFU and given as an input, and at inference the kit-specific threshold is supplied.

The NoC weights *w_X_*(*n*) are posteriors under a uniform NoC prior. To use another NoC prior *ρ*, one need only change the weights to *w_X_*(*n*)*ρ*(*n*)/ ∑*_n′_* *w_X_*(*n*^′^)*ρ*(*n*^′^); Q and the LRs at each fixed NoC are unchanged, and no retraining is needed. The LR averages over NoC only through these weights, so the NoC need not be determined first. In the PROVEDIt all-pairs comparison, varying the NoC prior to favour fewer or more contributors, using only the most probable NoC, or supplying the true NoC directly all yield similar results: AUCs of 0.938–0.949, 20,799–26,149 false links at LR > 10⁴ (Extended Data Fig. 3b), and 151–295 false links at LR > 10⁶ (compared with 211 in the main analysis; Supplementary Section S7.3).

### Common-contributor hypotheses and LR computation

This subsection explains why the weighted inner product of two Qs is precisely the common-contributor LR. Let *π*(*g*) be the population prior on genotypes. For a designated pair of latent contributors, *H_S_* has them share one genotype drawn from *π*, whereas *H_D_* draws the two independently. The other contributors are generated independently under the population model, with the same generating settings on both sides. A contributor here means each person within the declared number, including those with almost no signal in the profile. Consequently, when the declared number exceeds the actual number (for example, for a single-source profile), the LR for a true contributor decreases (Supplementary Section S4.3). Given the shared person’s genotype, the two pieces of evidence are conditionally independent. With *q_X_*(*g*) = *p*(*g* ∣ *E_X_*, *H_D_*), Bayes’ theorem gives^14^

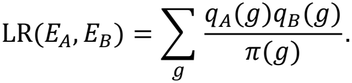

The weighted inner product is therefore an equivalent expression of this marginal likelihood ratio. Here *g* is the genotype at all loci; AR-STR replaces *q_X_* with the posterior estimated by the model, the first of the approximations listed below. The derivation is given in Supplementary Section S4.3.

In the implementation, the required distributions are approximated by locus-wise Q conditioned on NoC and contributor position. For profiles with *n* and *m* contributors, respectively, the common-contributor hypothesis selects a pair of shared positions uniformly and uses the same pair across loci, giving

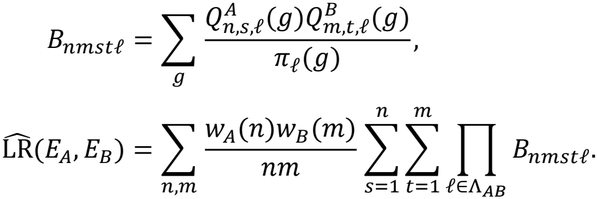

**Λ***_AB_* is the set of loci measured in both profiles. The Hardy–Weinberg prior is 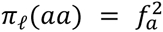 and *π_ℓ_*(*ab*) = 2*f_a_f_b_* (*a* ≠ *b*). PROVEDIt comparisons correct for population substructure with *F*_ST_, using the Balding–Nichols conditional formula^56^. With the likelihood written as *L_X_*(*g*) ∝ *Q_X_*(*g*)/*π*(*g*), the shared person’s genotype has probability *P*(*g*) under the common-contributor hypothesis, whereas under the independent-source hypothesis the second person is conditioned on the first, with joint probability *P*(*g*)*P*(*g*^′^ ∣ *g*); the locus factor is

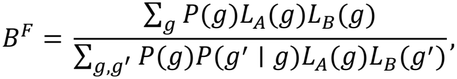

with *F* = *F*_ST_ = 0.01, the same value as used for the comparators STRmix and EuroForMix^38^. At *F* = 0 this reduces to the inner product above. The double sum in the denominator can be decomposed into inner products over allele counts, at a cost comparable to one inner-product operation (Supplementary Section S4.3). The main text summarizes this computation as “the weighted inner product of two Qs”: for *F* = 0 it is one inner product, and for *F* > 0 it is the ratio of two inner products (numerator and denominator); both are computed in batches by matrix multiplication. The factor for an uninformative locus (*Q* = *π*) is exactly 1; a known reference profile *r* is not inferred by the model but entered directly as a point mass, and its locus factor at *F* = 0 is *Q*(*r*)/*π*(*r*), whereas at *F* > 0 it is the conditional expression *L*(*r*)/ ∑*_g_ L*(*g*)*P*(*g* ∣ *r*). Q is still inferred under the Hardy–Weinberg prior; the correction acts only on the comparison, so neither re-inference nor retraining is needed. The pruned search does not apply this correction (*F* = 0), because the pruning upper bound in the current implementation holds only for a single inner product (Supplementary Section S5). The hypotheses use consistent NoC priors^7^; *w_X_*(*n*) corresponds to the NoC posterior under the independent-source hypothesis and is estimated in the implementation by the softmax of the NoC classification head. Products across loci are first averaged over all pairs of shared positions and then combined using the NoC weights.

The expressions above specify the generative relation of the shared positions, but other, independently drawn contributors may still carry the same genotype by chance. The search labels for the public data are based on at least one known common contributor. For fixed *n*, *m*, *s*, *t*, the conditional distribution of the common genotype is obtained by normalizing *P*(*g*)*L_A_*(*g*)*L_B_*(*g*), which for *F* = 0 is *Q_A_*(*g*)*Q_B_*(*g*)/*π*(*g*).

This computation involves three main approximations. First, the model’s Q replaces the true posterior; second, the factors of the individual loci are multiplied at fixed NoC and shared positions (Supplementary Section S7.2.5); and third, *F*_ST_ acts only on the shared pair of positions, while the other contributors are still integrated under the Hardy–Weinberg prior (for the approximation in the NoC weights, see Supplementary Section S4.3). The errors introduced by these approximations cannot be ruled out by construction, so we test the values of 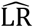 directly with the LR of the LR on simulated data and real profiles (Supplementary Section S4.4, “PROVEDIt all-pairs comparison and timing” and Fig. 5).

### Q storage and GPU pairing

The GPU path scores large numbers of pairs at once, so Q must be stored as vectors that can enter matrix multiplication directly and do not overflow when saved in float16. For each locus, the vector scaled by the population prior is defined as

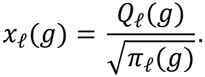

The database stores *x_ℓ_*/*c_ℓ_* in float16, where

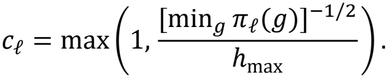

Here, ℎ_max_ is a constant slightly below the float16 maximum (Supplementary Table S27), so that stored values do not overflow. For each shared locus, the vectors of all contributor positions of the query and candidate profiles are arranged as matrices, and matrix multiplication yields all locus-wise overlaps. The results are accumulated across loci in log space, followed by log-sum-exp over contributor positions and NoC; the full procedure is given in Supplementary Algorithm S2.

### Pruned CPU search for daily casework

In an operational database the vast majority of pairs are unrelated, so the CPU path first uses computationally cheap upper bounds to exclude candidates that cannot reach the threshold and fully scores only the remaining pairs; bounds of this kind are used in maximum inner-product search^57^. For non-negative prior-scaled vectors *x*, *y*, select a set *K* of stored coordinates and denote the remaining coordinates by *R*. The inner product splits into a computed part and a remainder:

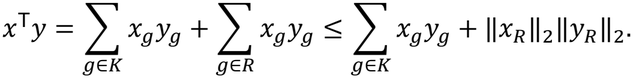

This Cauchy–Schwarz bound requires only the selected coordinates and the squared norms of the remainder, without reading the whole probability table. The remainder also satisfies 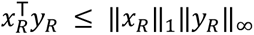 ≤ ‖*x_R_* ‖_1_‖*y_R_*‖_∞_, so the smaller of the two bounds can be used. The index stores the largest coordinates of each candidate vector, their values and the remainder norm; for the query vector, the known part of the inner product is computed on the same coordinates. Coarse screening reads the *k*_0_ = 8 largest coordinates and, when necessary, refines the bound with *k*_1_ = 64 coordinates. These two numbers control the cost and tightness of the bound computation. Pairs that pass the screening are still scored with the full Q to compute the LR.

All locus-wise upper bounds are non-negative. Multiplying them for fixed contributor positions and summing with the same position and NoC weights gives an upper bound *U_AB_* for the whole comparison. When the pairs with 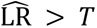 are requested, a pair is excluded only if *U_AB_* < *T*. The results after upper-bound pruning are therefore identical to those of computing 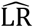 in full for all pairs, and no qualifying pair is missed. The propagation of the bounds and the computation of the remainder norms are described in Supplementary Section S5.

The CPU kernel computes the bounds in double precision; the remainder norms on the index side are rounded upwards, and each locus-wise bound is multiplied by 1 + 5 × 10^−7^ and the final bound by 1 + 10^−9^, to prevent floating-point rounding from shrinking a bound. Only surviving candidates have their full Q read and scored. The CPU measurements in this paper use *T* = 10^4^ (Algorithm 3, in which PairScore is the score of Supplementary Algorithm S2 with *F* = 0). The fraction of comparisons scored in full lies between *pr* + (1 − *p*)*a* and *p* + (1 − *p*)(*a* + *w*), where *p* is the fraction of pairs sharing a contributor, *r* the fraction of those above *T*, and *a* and *w* the fractions of non-sharing pairs that exceed *T* or stay below it yet pass fine screening (Supplementary Section S5). In a sparse database *p* < 10^−4^ and a calibrated LR gives *a* ≤ 1/*T*, so the cost is set by *w*; it was 0.0010 on PROVEDIt (at most 0.0068, for pairs of four-person mixtures), and 48 of the 6.2 million comparisons with the 40,000 added mixtures were scored. A 21-locus Q takes 314 KB in float16 and its coarse-screening index 15 KB, about 420 GB and 20 GB for the 1.4 million crime-scene profiles of CODIS.

#### Algorithm 3

Pruned search

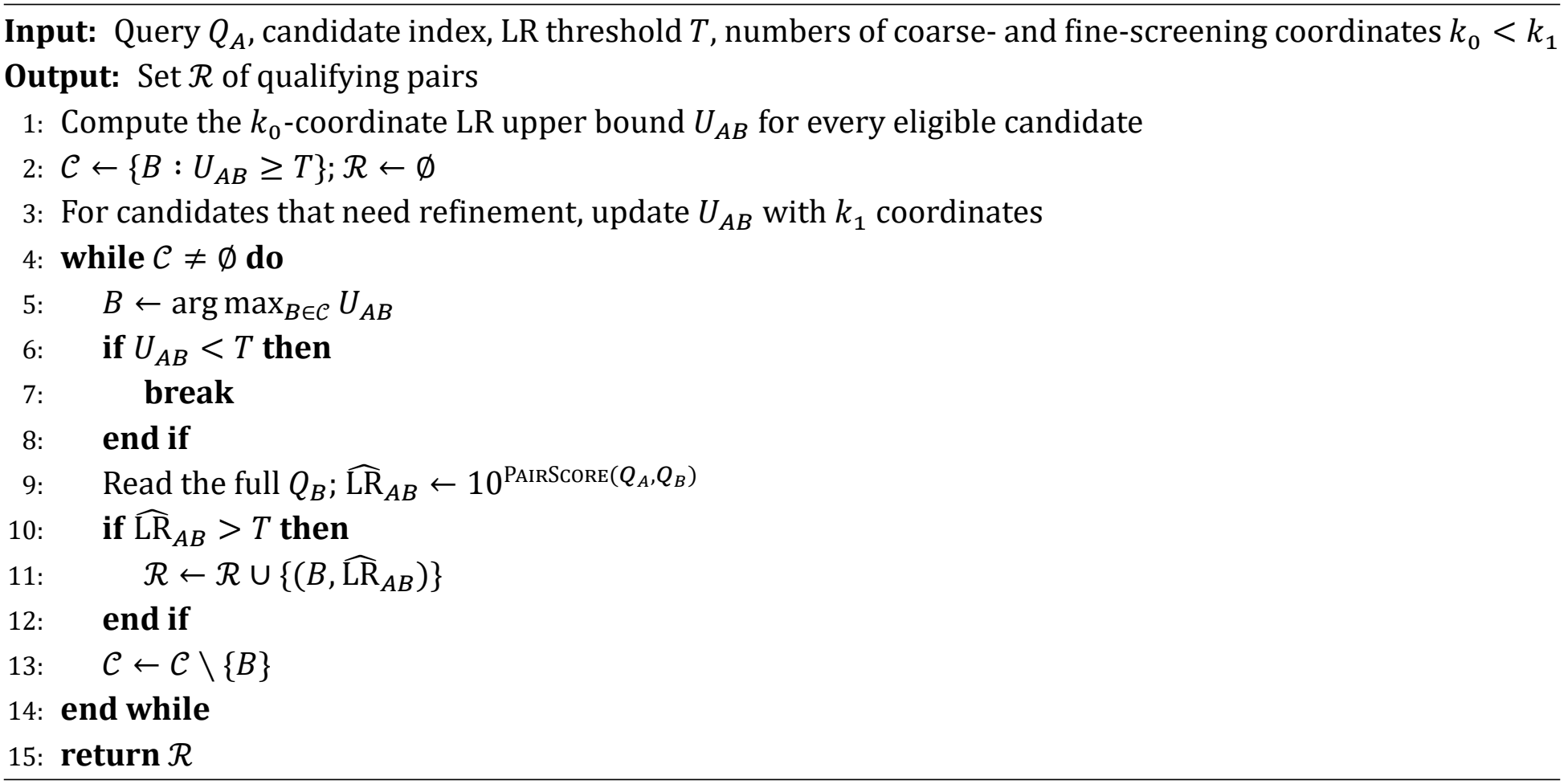

### Reference-to-mixture evaluation

The data are published PG validation data with STRmix 2.6 scores, and the mixtures are GlobalFiler two- to four-person mixtures from PROVEDIt RD140003^38^. Each mixture is compared with the reference profiles of known contributors and of noncontributors, giving 1,257 positive and 1,257 negative comparisons, each set comprising 308, 441 and 508 comparisons for NoC 2, 3 and 4, respectively. AR STR computes referencetomixture LRs with its own NoC weights; the STRmix values are taken from the supplementary data of Riman et al. and matched row by row on profile and reference identifiers. The inputs to both systems come from the filtered profile files released with PROVEDIt^32^.

Unless stated otherwise, the PROVEDIt inputs to AR-STR are processed with kit-specific analytical thresholds determined from the baseline noise of single-source profiles, namely 39 RFU for Global-Filer, 18 RFU (28 cycles) and 57 RFU (29 cycles) for Identifiler Plus, 70 RFU for Fusion 6C and 74 RFU for PowerPlex 16 HS (Supplementary Section S3), with results for other thresholds given in Supplementary Section S7.3; the STRmix analyses of Riman et al. used 35–65 RFU, depending on the dye channel^38^. The data and settings behind these STRmix results have been discussed^58,59^. A later study noted that the prior filtering removes some stutter peaks^60^; because this was then the only large public benchmark allowing comparison with STRmix, we nevertheless use it for comparison.

The 2 positive and 516 negative comparisons with LR = 0 in the original study have no finite logarithm; they remain in the denominators of the Tippett plots but are excluded from the numerical comparison of log₁₀LR. Following the settings of Riman et al.^38^, both systems use allele frequencies from the same population (NIST 1036 US Caucasians) and the same *F*_ST_ = 0.01; AR-STR applies this correction only to the compared pair of positions (see “Common-contributor hypotheses and LR computation”). Of the noncontributor reference profiles, 64% belong to the African American, Hispanic and Asian samples of NIST 1036 (Supplementary Section S7.5), and every system computes the LRs with the Caucasian frequencies.

The Tippett plots show, separately for known-contributor and noncontributor comparisons, the proportion of LRs strictly greater than each threshold. Discrimination is assessed with receiver operating characteristic (ROC) curves and the AUC, and the numbers of true positives (TP), false negatives (FN), false positives (FP) and true negatives (TN) are listed at specified LR thresholds. The comparison with STRmix reports Spearman rank correlations and paired log_10_ LR differences separately for positives and negatives. The handling of the few reference profiles that lack loci or contain genotypes outside the model’s output table is described in Supplementary Section S7.5. With 1,257 noncontributor comparisons, the 1/T check can test T only up to about 10³.

### Deconvolution and posterior calibration on real profiles

The deconvolution comparison uses all 526 GlobalFiler two-person mixtures in PROVEDIt RD14-0003 and all GlobalFiler three-, four- and five-person mixtures among the 5,503 profiles of the all-pairs comparison (484, 527 and 468 profiles, respectively)^32^. Different injection times of the same mixture recipe are treated as different profiles, and confidence intervals are obtained by resampling donor sets 2,000 times (8 donor sets for two-person and 7 for three-person mixtures). Both systems are fixed at the true NoC and do not condition on reference profiles; EuroForMix is fitted to the two- and three-person mixtures. The two systems read the same peak table, filtered to keep peaks of at least 50 RFU, remove off-ladder peaks lying outside the allelic ladder and retain at most the 8 highest peaks at each locus. AR-STR also uses 50 RFU as the analytical threshold given to the model as input. The full EuroForMix settings are given in Supplementary Section S8.1.

The comparison is made on a common genotype representation. For each profile and locus, the state set consists of the alleles represented in EuroForMix plus one state representing any unobserved allele. AR-STR genotype probabilities are summed onto this set, the merged allele 99 of EuroForMix is treated as the unobserved state, and true genotypes are converted by the same rule. Loci with only a single state carry no information for inference and are excluded. The mapping of contributors does not use the ground truth: donors are ranked by nominal ratio and positions by estimated mixture proportion, and a donor with a unique nominal ratio is mapped to the position of the same rank; donors with equal nominal ratios (for example, 1:1) are scored with the distribution averaged over the positions at those ranks.

For each contributor and locus, let *p* be the probability of the true genotype and *p*_<_ the total probability of the genotypes ranked before it. The expected coverage at nominal level *γ* is min{1, max[0, (*γ* − *p*_<_)/*p*]}, that is, the probability that the true genotype is covered when genotypes are included in decreasing order of probability and the boundary genotype is handled by randomization. This is a randomized version of expected coverage^40^ for discrete genotypes. Mixture proportions are evaluated through the estimated proportion of the major contributor, with the truth taken separately as the nominal (prepared) ratio and as the peak-height share computed from the known genotypes. The latter uses only loci at which the two contributors share no allele and have no alleles one repeat apart, and sums the peak heights of each person’s alleles.

Because Q is an explicit posterior for each locus and each contributor, it can also be checked entry by entry against the known genotypes (Supplementary Section S8.4, Supplementary Table S26).

### Evaluation on simulated data and common genotypes

Simulation validation of the model additionally uses profiles generated with the same allele frequency table by genDataset, the generating function of EuroForMix 4.2.5, which is an implementation separate from the PyTorch simulator used for training; these cover NoC 2 to 5, GF21 and IDPlus15, one and three replicates, with and without added peaks outside the allele table, giving 32 evaluation conditions with 192 inputs each. Some conditions are transformations of the same base profiles, so these groups are not mutually independent experimental replicates. Each group is evaluated by the token NLL with the ground truth as prefix, the locus-first NLL, token accuracy, the mean absolute error (MAE) of the mixture proportions and NoC accuracy. Overall results are averages over groups (Supplementary Section S7.7). The MAE of the mixture proportions is computed between point estimates and the generating truth. Supplementary Fig. S7 averages the one- and three-replicate groups with equal weight.

To understand which genotype the model believes two profiles share behind a high or low LR, the common-genotype check selects 80 pairs each of TP, FN and FP, classified at LR > 10^4^, from pairs in which both profiles are two- or three-person mixtures (TP and FN are restricted to pairs sharing exactly one contributor; each class takes the pairs with the smallest hash values of their pair identifiers, and classes with fewer than 80 pairs are taken in full). For a given common-contributor position and locus, the conditional genotype distribution is proportional to *P*(*g*)*L_A_*(*g*)*L_B_*(*g*) (which is *Q_A_*(*g*)*Q_B_*(*g*)/*π*(*g*) when *F* = 0), and is then integrated according to the share of each combination of positions and NoC in the reported LR. In the TP and FN strata, which have ground truth for the common contributor, the locus-wise hit rate of the most probable genotype and the mean probability assigned to the true genotype are computed.

### PROVEDIt all-pairs comparison and timing

Common-source identification uses 5,503 two- to five-person mixtures that can be linked to known contributors, from four kits: GlobalFiler (2,005), Identifiler Plus (2,916), Fusion 6C (356) and PowerPlex 16 HS (226). Pairs across kits use only the loci measured in both profiles. PowerPlex 16 HS does not measure D2S1338 and D19S433; during Q construction, these two loci are masked out so that Q equals the prior and the locus LR factor is 1 within storage precision. One locus of one Fusion 6C profile is handled in the same way. Contributor labels are scoped to the original data project, so that identical abbreviations used in different projects are not mistaken for the same person. Each pair of profiles is counted once, excluding the diagonal. A pair is labelled positive whenever the two profiles have at least one known contributor in common. This ground-truth event is used to evaluate search utility, whereas the hypotheses of the LR are defined by the designated common-contributor model described above.

The calibration of the LR is checked with the LR of the LR^29,30^. We bin the reported log_10_ LR into bins of width 1 and compute, for each bin, the ratio of the probability that a pair sharing exactly one contributor falls into it to the probability that a non-sharing pair does. The 5,503 profiles come from 37 donor sets; each donor-set pair is weighted equally in the computation, and confidence intervals are obtained by resampling donor sets 2,000 times (the pairs between the drawn sets enter the resample together). A resample in which either group has no pairs in a bin is counted as ±∞, so intervals can be open. The 1/T check is additionally computed with equal weight for each non-sharing donor-set pair, that is, the proportion of pairs with LR > T is first computed within each donor-set pair and then averaged, and its confidence intervals are likewise obtained by resampling donor sets.

Fig. 2f compares other systems with the same method, each using *F*_ST_ = 0.01. The reference-to-mixture values of STRmix and EuroForMix are both taken from the supplementary data of Riman et al., with each mixture weighted equally and resampling by the donor set of the mixture; STRmix comparisons with LR = 0 enter only the denominator. The 106 profiles of the CommonLR comparison are likewise analysed as pairs sharing exactly one contributor versus non-sharing pairs, with donor-set pairs weighted equally (Supplementary Section S7.6). Fig. 5c applies the same method to the semi-synthetic data (Supplementary Section S7.2.3). All panels of Fig. 2f and Fig. 5 show only bins with at least 5 clusters (donor-set pairs or mixtures) in each of the two groups.

The all-pairs network (Extended Data Fig. 2) uses each profile as a node and draws, separately, the detected links above a fixed threshold and the known common-contributor links. The two panels share the node order, and all qualifying edges are drawn; the plotting settings are given in Supplementary Section S7.1.

Computational efficiency on complete inputs is measured separately on 23,597 PROVEDIt profiles, including single-source profiles and mixtures (all GlobalFiler and Identifiler Plus profiles that have peaks at the kit-specific analytical threshold). All inputs go through the same Q construction and comparison procedure. The comparisons cover the GF21 representation, the IDPlus15 representation and cross-kit pairs between the two, which combine only the loci measured in both profiles. The GPU is an NVIDIA GeForce RTX 5090 with 32 GB of memory. Dense scoring uses 32-bit floating point (FP32) with TensorFloat-32 (TF32) disabled and without upper-bound pruning. The timed run multiplies the locus-wise factors in double precision instead of summing their logarithms and returns the same links up to pairs within about 10^−6^ of the threshold (Supplementary Section S6.3). The times for input preparation, model inference and Q construction, packing, and scoring of all pairs (including the population-structure correction) are recorded separately.

The EuroForMix CommonLR comparison uses a separate set of 106 profiles, giving 5,565 pairs. These profiles were obtained by randomly drawing 200 profiles, with a fixed random seed, from the GlobalFiler mixtures with at least 16 effective loci, and then keeping those with a true NoC of 2 or 3. EuroForMix CommonLR follows the formula of calcCommonLR, computing the LR for each pair of contributor positions over the full set of alleles in the frequency table and then averaging over positions with equal weight (Supplementary Section S7.4). EuroForMix follows the true-NoC path of each profile; AR-STR instead integrates over its own weights for NoC 2 to 5, with scores taken from the same Q as in the all-pairs comparison; a sensitivity analysis in which Q is rebuilt from the EuroForMix peak tables is given in Supplementary Section S7.4. The EuroForMix settings are given in Supplementary Section S8.1.

## Data sources and permissions

The PROVEDIt profiles are publicly available, and collection of the original samples was approved by the Institutional Review Board of Boston University School of Medicine (protocol H-31941)^32^; the comparison data of Riman et al. are also publicly available^38^. No participants were recruited for this study.

## Use of generative AI

Codex (OpenAI) and Claude (Anthropic) were used to assist with software development and debugging, as well as manuscript preparation, including English-language editing. The authors reviewed and revised the outputs and take responsibility for the final manuscript.

## Data availability

The public PROVEDIt profiles and known-contributor information are available from the original data resource (https://lftdi.camden.rutgers.edu/provedit/files/)^32^, and the STRmix comparison uses the validation data published with Riman et al. (https://doi.org/10.1371/journal.pone.0256714)^38^. The summary data underlying each figure will be made publicly available upon publication. The Qs and all-pairs LRs of the PROVEDIt profiles, the per-cell results of the deconvolution comparison, the EuroForMix fit outputs and the population allele frequency tables used in the PROVEDIt analyses will be deposited in Zenodo upon publication. Supplementary Information will be made available upon publication.

## Code availability

The code for the simulator, model architecture, training, Q construction and search, together with the configurations and plotting scripts needed to reproduce the results of this article, will be made publicly available on GitHub and archived in Zenodo upon publication. The code will be licensed under GPL-3.0; the model weights and data used in the PROVEDIt analyses will be licensed under CC BY 4.0, except that the original files from PROVEDIt and files converted from them remain subject to the original PROVEDIt terms.

## Acknowledgements

We thank our colleagues at the Forensic Biology Division, Forensic Science Center, Criminal Investigation Bureau, for supporting this work.

## Funding

The authors declare no relevant funding.

## Author contributions

Y.-C.Y. conceived the study, developed the method and software, performed all analyses and wrote the manuscript. Y.-T.W. supervised the study and revised the manuscript. C.-C.T. contributed to supervision. All authors reviewed and approved the final manuscript.

## Competing interests

The authors declare no competing interests.

## Extended Data

**Extended Data Fig. 1.**
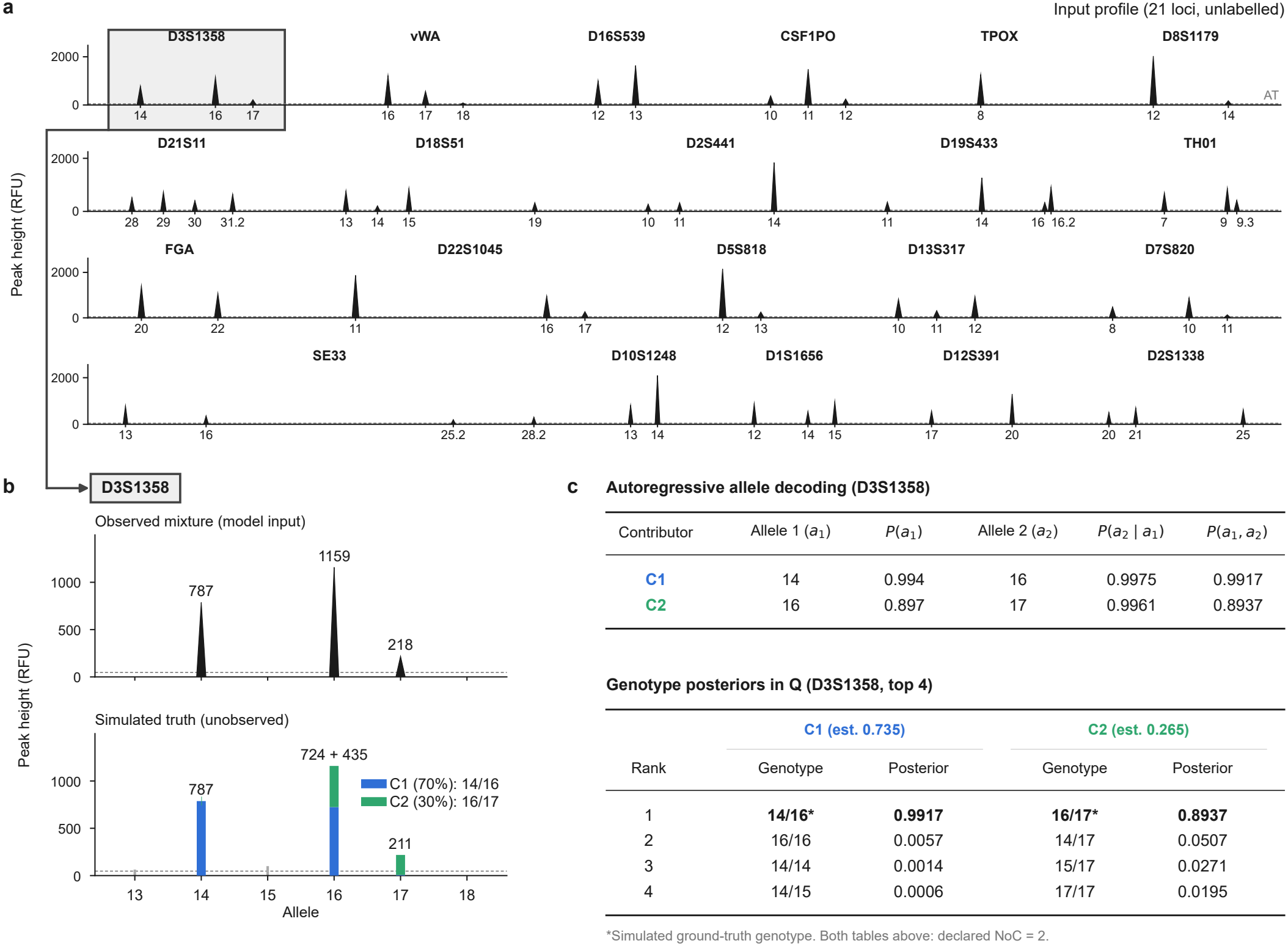
Worked example: from one simulated two-contributor profile to Q. The asterisked true genotypes rank first for both contributors, and Q keeps the full ranked table. a, Observed 21-locus electropherogram (EPG) supplied to AR-STR as unlabelled peak heights (RFU); dashed lines indicate the analytical threshold (AT), and the boxed locus (D3S1358) is expanded below. b, Observed D3S1358 peaks (top) and the hidden simulated contributor breakdown (bottom; C1 at 70%, 14/16; C2 at 30%, 16/17), showing allele sharing at 16. c, AR-STR outputs for D3S1358: sequential allele-token probabilities (top) and resulting genotype posteriors stored in matrix Q with estimated mixture proportions (bottom). Asterisks denote true genotypes. Q contains these posteriors for every locus and for each declared NoC from 2 to 5, with a weight per NoC. The profile is an illustrative draw from the training simulator.

**Extended Data Fig. 2.**
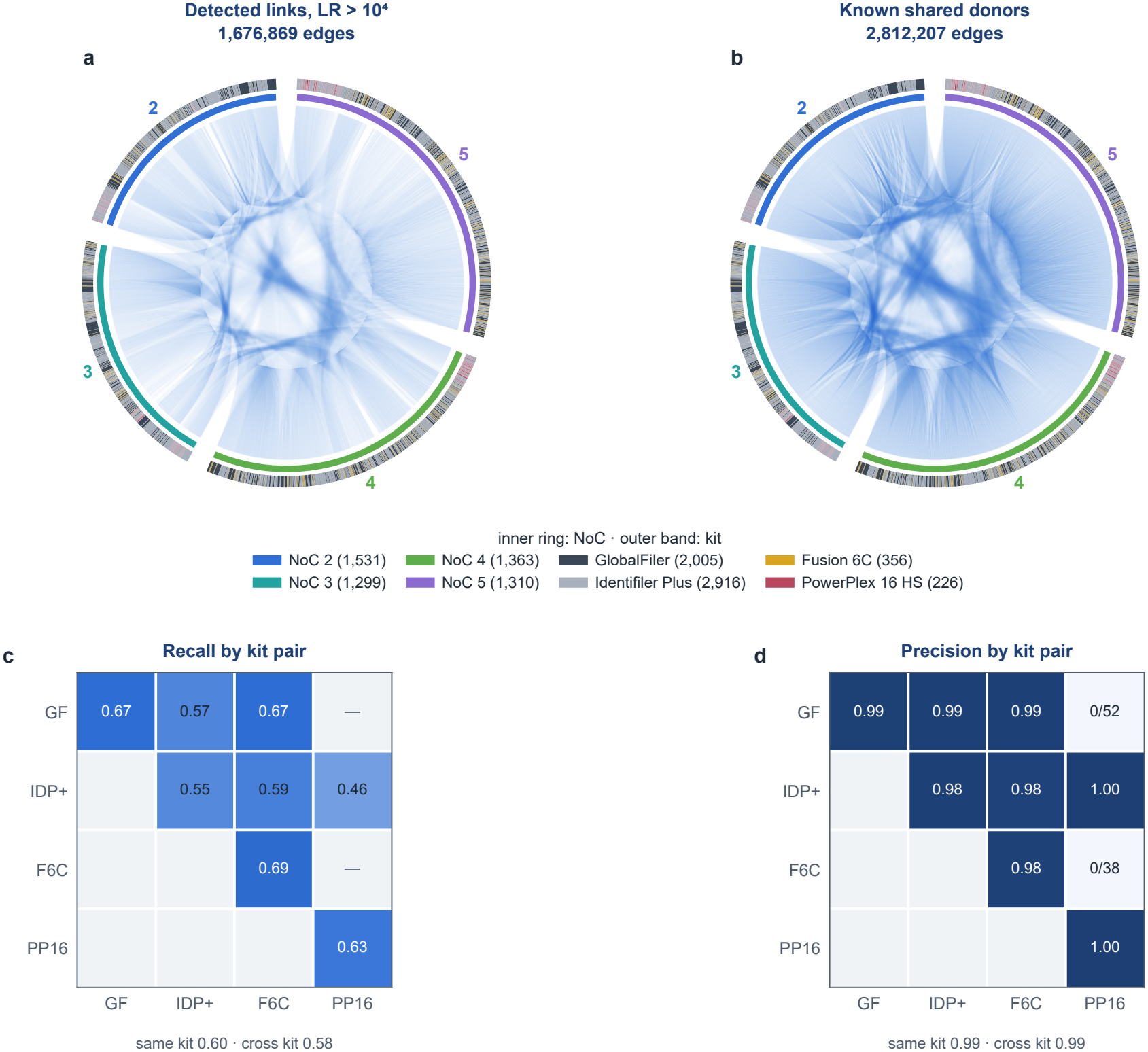
Chord diagrams of all-pairs associations in PROVEDIt and cross-kit search. a,b, Panel a looks like a thinner copy of panel b: search links follow the known shared contributors, and the missing chords are true links below 10⁴. a, Search links with LR > 10⁴; b, pairs known to share at least one contributor. Both diagrams contain the same 5,503 profiles and use the same node order and plotting scale; the inner-ring colour indicates NoC, and the thin outer band indicates the kit used for each profile. c,d, Cross-kit cells match same-kit cells: evidence typed with old and new kits can be searched together. Recall and precision by kit pair (threshold LR > 10⁴); “—” marks kit pairs with no common contributor. In d, 0/52 and 0/38 indicate that these kit pairs have no common contributor and that all 52 and 38 links with LR > 10⁴, respectively, are false links. GF, GlobalFiler; IDP+, Identifiler Plus; F6C, Fusion 6C; PP16, PowerPlex 16 HS. The corresponding sorted pair matrix is shown in Fig. 4a.

**Extended Data Fig. 3.**
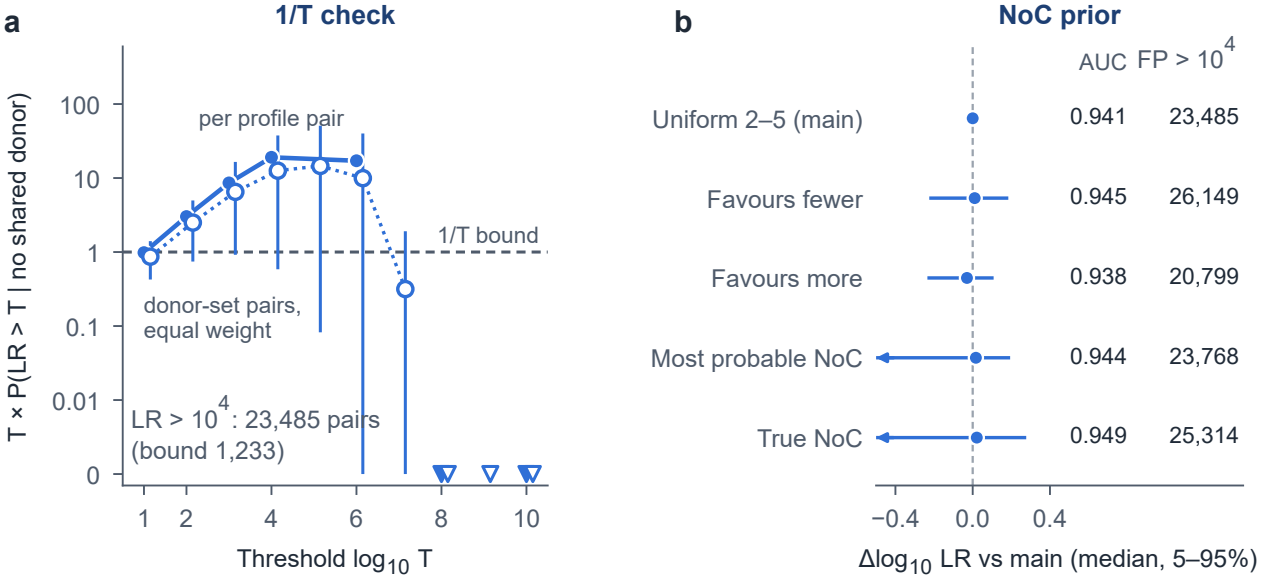
1/T check and NoC prior for the all-pairs LRs of AR-STR. All pairs among the 5,503 PROVEDIt mixtures; the LR of the LR is shown in Fig. 5b. a, Points rise above the dashed line between 10² and 10⁶: false links exceed what a valid LR allows, about 19-fold at 10⁴. The vertical axis is *T* × *P*(LR > *T*), which does not exceed 1 for a valid LR (dashed line); filled points are per-pair counts, open points weight the non-sharing donor-set pairs equally, and error bars are 95% intervals from resampling donor sets; values of 0 are shown as triangles on the bottom line and are not connected to other points. b, Medians sit at 0 and the AUC and false links barely move: the NoC prior hardly changes the LRs. Change in log_10_ LR relative to the main analysis (uniform over 2–5) when only the NoC weights are changed (points, medians; lines, 5%–95%); the right-hand columns give the all-pairs AUC and the number of false links (FP) with LR > 10⁴.

**Extended Data Table 1.** Comparison of AR-STR with existing database search systems. Compare the rows on per-profile inference, comparison type and reported scale: of the four systems, only AR-STR performs mixture-to-mixture search at database scale without slow per-profile fits. The description of DBLR is taken from its official website (https://www.strmix.com/dblr/); for EuroForMix CommonLR, see https://github.com/oyvble/euroformix/blob/v4.2.5/NEWS.md.

| Feature | AR-STR (this study) | DBLR (with STRmix) | EuroForMix CommonLR | ProbRank |
|---|---|---|---|---|
| Comparison type | Reference-to-mixture; mixture-to-mixture | Reference-to-mixture; mixture-to-mixture | Mixture-to-mixture | Mixture against database reference profiles<sup>12</sup> |
| Per-profile inference | Amortized inference; about 0.2–0.3 s per profile on a CPU, with time and memory barely increasing with the true NoC (Table 1a, Supplementary Section S6.2) | STRmix MCMC; in validation, 4 min on average (two persons) to about 12 h (five persons)<sup>10</sup> | Per-profile maximum-likelihood fit; time and memory grow exponentially with the number of unknown contributors (Supplementary Sections S6.1 and S6.2) | EuroForMix quantitative model<sup>12</sup> |
| Number of contributors | Need not be specified; integrates over NoC 2–5 | Set in STRmix, or integrated over a range<sup>8</sup> | Must be specified for each fit; can be integrated across NoC by marginal likelihood (Supplementary Section S7.6) | Must be specified<sup>61</sup> |
| Kits | One model; cross-kit pairs use shared loci | Follows STRmix kit settings | Follows EuroForMix kit settings | Follows EuroForMix kit settings |
| Pairwise computation | Inner product of Q: GPU matrix multiplication or CPU upper-bound pruning | Uses stored deconvolution results; the developer states that millions of LRs can be computed within seconds | Computed pair by pair from the two fit results | LR computed for each candidate reference profile |
| GPU | Inference and pairing | Developer states that it runs on an ordinary PC | Not used | Not mentioned |
| Reported scale and cost | Database of more than 20,000 profiles built and about 278 million pairs compared in about 4 min | Reuses deconvolution results from individual case analyses | Comparison in this study: 106 two- to three-person mixtures, 5,565 pairs | Stated to be adequate for routine use<sup>12</sup> |
| Availability | Open code and recipe | Commercial software | Open-source R package | Integrated into the Netherlands Forensic Institute’s DNAStatistX<sup>12,61</sup> |

## Notes

### Competing Interest Statement

The authors have declared no competing interest.

### Summary of Updates

Abstract revised for clarity. No changes to the main text, figures, tables or results.

## References

1. Coble, M. D. & Bright, J.-A. Probabilistic genotyping software: An overview. Forensic Science International: Genetics 38, 219–224 (2019).

2. Bright, J.-A. et al. Developmental validation of STRmix, expert software for the interpretation of forensic DNA profiles. Forensic Science International: Genetics 23, 226–239 (2016).

3. Bleka, Ø., Storvik, G. & Gill, P. EuroForMix: An open source software based on a continuous model to evaluate STR DNA profiles from a mixture of contributors with artefacts. Forensic Science International: Genetics 21, 35–44 (2016).

4. Ludeman, M. J. et al. Developmental validation of GlobalFiler PCR amplification kit: A 6-dye multiplex assay designed for amplification of casework samples. International Journal of Legal Medicine 132, 1555–1573 (2018).

5. Moretti, T. R. et al. Internal validation of STRmix for the interpretation of single source and mixed DNA profiles. Forensic Science International: Genetics 29, 126–144 (2017).

6. Nozownik, S., Hicks, T., Basset, P. & Castella, V. Searching national DNA databases with complex DNA profiles: An empirical study using probabilistic genotyping. Forensic Science International: Genetics 76, 103208 (2025).

7. Slooten, K. & Caliebe, A. Contributors are a nuisance (parameter) for DNA mixture evidence evaluation. Forensic Science International: Genetics 37, 116–125 (2018).

8. McGovern, C. et al. Performance of a method for weighting a range in the number of contributors in probabilistic genotyping. Forensic Science International: Genetics 48, 102352 (2020).

9. Graversen, T. & Lauritzen, S. Computational aspects of DNA mixture analysis: Exact inference using auxiliary variables in a Bayesian network. Statistics and Computing 25, 527–541 (2015).

10. San Diego Police Department Crime Laboratory. STRmix v2.6 Validation and Performance Check. https://www.sandiego.gov/sites/default/files/strmixv2.6validationandperformancecheck_08-01-2019.pdf (2019).

11. Susik, M., Schönborn, H. & Sbalzarini, I. F. Hamiltonian Monte Carlo with strict convergence criteria reduces run-to-run variability in forensic DNA mixture deconvolution. Forensic Science International: Genetics 60, 102744 (2022).

12. Hoogenboom, J., Sijen, T. & Benschop, C. C. G. ProbRank: An efficient DNA database search method for complex mixtures per a quantitative likelihood ratio model. Forensic Science International: Genetics 65, 102884 (2023).

13. Garza Sanchez, C., Coble, M. D., Taylor, D. & Kalafut, T. Probabilistic searching of databases compared to binary CODIS eligibility: An improved methodology for maximizing investigative leads using short tandem repeat DNA profiles. Forensic Science International: Genetics 84, 103521 (2026).

14. Slooten, K. Identifying common donors in DNA mixtures, with applications to database searches. Forensic Science International: Genetics 26, 40–47 (2017).

15. Bright, J.A., Taylor, D., Kerr, Z., Buckleton, J. & Kruijver, M. The efficacy of DNA mixture to mixture matching. Forensic Science International: Genetics 41, 64–71 (2019).

16. Taylor, D. & Abarno, D. Using big data from probabilistic genotyping to solve crime. Forensic Science International: Genetics 57, 102631 (2022).

17. Basset, P., Toulemont, L., Hicks, T. & Castella, V. Value of DNA mixture-to-mixture comparisons within an operational context. Forensic Science International: Genetics 73, 103110 (2024).

18. Bleka, Ø., Bouzga, M., Fonneløp, A. & Gill, P. dnamatch2: An open source software to carry out large scale database searches of mixtures using qualitative and quantitative models. Forensic Science International: Genetics Supplement Series 6, e404–e406 (2017).

19. Butler, J. M., Kline, M. C. & Coble, M. D. NIST interlaboratory studies involving DNA mixtures (MIX05 and MIX13): Variation observed and lessons learned. Forensic Science International: Genetics 37, 81–94 (2018).

20. Buckleton, J. S., Bright, J.A., Cheng, K., Budowle, B. & Coble, M. D. NIST interlaboratory studies involving DNA mixtures (MIX13): A modern analysis. Forensic Science International: Genetics 37, 172–179 (2018).

21. Cranmer, K., Brehmer, J. & Louppe, G. The frontier of simulation-based inference. Proceedings of the National Academy of Sciences 117, 30055–30062 (2020).

22. Reuter, A., Rudner, T. G. J., Fortuin, V. & Rügamer, D. Can transformers learn full Bayesian inference in context? in Proceedings of the 42nd International Conference on Machine Learning vol. 267 51531–51582 (2025).

23. Papamakarios, G. & Murray, I. Fast ε-free inference of simulation models with Bayesian conditional density estimation. in Advances in Neural Information Processing Systems 29 (2016).

24. Hermans, J., Begy, V. & Louppe, G. Likelihoodfree MCMC with amortized approximate ratio estimators. in Proceedings of the 37th International Conference on Machine Learning vol. 119 4239–4248 (2020).

25. Müller, S., Hollmann, N., Pineda Arango, S., Grabocka, J. & Hutter, F. Transformers can do Bayesian inference. in International Conference on Learning Representations (2022).

26. Gloeckler, M., Deistler, M., Weilbach, C. D., Wood, F. & Macke, J. H. All-in-one simulation-based inference. in Proceedings of the 41st International Conference on Machine Learning vol. 235 15735–15766 (2024).

27. Uria, B., Murray, I. & Larochelle, H. A deep and tractable density estimator. in Proceedings of the 31st International Conference on Machine Learning (eds. Xing, E. P. & Jebara, T.) vol. 32 467–475 (PMLR, 2014).

28. Ryan, K., Williams, D. G. & Balding, D. J. Encoding of low-quality DNA profiles as genotype probability matrices for improved profile comparisons, relatedness evaluation and database searches. Forensic Science International: Genetics 25, 227–239 (2016).

29. Leeuwen, D. A. van & Brümmer, N. The distribution of calibrated likelihood-ratios in speaker recognition. in Proceedings of Interspeech 2013 1619–1623 (2013).

30. Hannig, J. & Iyer, H. Testing for calibration discrepancy of reported likelihood ratios in forensic science. Journal of the Royal Statistical Society Series A: Statistics in Society 185, 267–301 (2022).

31. Hannig, J., Riman, S., Iyer, H. & Vallone, P. M. Are reported likelihood ratios well calibrated? Forensic Science International: Genetics Supplement Series 7, 572–574 (2019).

32. Alfonse, L. E., Garrett, A. D., Lun, D. S., Duffy, K. R. & Grgicak, C. M. A large-scale dataset of single and mixed-source short tandem repeat profiles to inform human identification strategies: PROVEDIt. Forensic Science International: Genetics 32, 62–70 (2018).

33. United States Court of Appeals for the Sixth Circuit. United States v. Gissantaner, 990 F.3d 457. (2021).

34. Uria, B., Côté, M.A., Gregor, K., Murray, I. & Larochelle, H. Neural autoregressive distribution estimation. Journal of Machine Learning Research 17, 1–37 (2016).

35. Gneiting, T. & Raftery, A. E. Strictly proper scoring rules, prediction, and estimation. Journal of the American Statistical Association 102, 359–378 (2007).

36. Owen, A. B. Monte Carlo Theory, Methods and Examples. (https://artowen.su.domains/mc/, 2013).

37. Wagenmakers, E.J., Lodewyckx, T., Kuriyal, H. & Grasman, R. Bayesian hypothesis testing for psychologists: A tutorial on the Savage–Dickey method. Cognitive Psychology 60, 158–189 (2010).

38. Riman, S., Iyer, H. & Vallone, P. M. Examining performance and likelihood ratios for two likelihood ratio systems using the PROVEDIt dataset. PLOS ONE 16, e0256714 (2021).

39. Talts, S., Betancourt, M., Simpson, D., Vehtari, A. & Gelman, A. Validating Bayesian inference algorithms with simulation-based calibration. arXiv preprint arXiv:1804.06788 (2018).

40. Hermans, J., et al. A trust crisis in simulationbased inference? Your posterior approximations can be unfaithful. Transactions on Machine Learning Research https://arxiv.org/abs/2110.06581 (2022).

41. Taylor, D., Buckleton, J. & Evett, I. Testing likelihood ratios produced from complex DNA profiles. Forensic Science International: Genetics 16, 165–171 (2015).

42. Buckleton, J. S. et al. Are low LRs reliable? Forensic Science International: Genetics 49, 102350 (2020).

43. Pryor, Y. et al. National and statelevel datasets of United States forensic DNA databases 2001– 2025. Scientific Data 13, 1322 (2026).

44. Federal Bureau of Investigation. National DNA Index System (NDIS) Operational Procedures Manual, Version 15 (effective 1 July 2026). https://le.fbi.gov/file-repository/ndis-operational-procedures-manual.pdf (2026).

45. Nederlands Forensisch Instituut. Jaarverslag 2006 van de Nederlandse DNADatabank Voor Strafzaken. https://dnadatabank.forensischinstituut.nl/site/binaries/site-content/collections/documents/2018/11/01/2006-kennismaken-met-de-nederlandse-dna-databank-voor-strafzaken/dna-jaarverslag-2006.pdf (2007).

46. National Policing Improvement Agency. National DNA Database Annual Report 2007–09. https://assets.publishing.service.gov.uk/media/5a7b2ecced915d429748d635/ndnad-ann-report-2007-09.pdf (2009).

47. Taylor, D. & Humphries, M. A. deepNoC: A deep learning system to assign the number of contributors to a short tandem repeat DNA profile. Forensic Science International: Genetics 83, 103434 (2026).

48. Cowell, R. G., Graversen, T., Lauritzen, S. L. & Mortera, J. Analysis of forensic DNA mixtures with artefacts. Journal of the Royal Statistical Society: Series C (Applied Statistics) 64, 1–48 (2015).

49. Cowell, R. G. A unifying framework for the modelling and analysis of STR DNA samples arising in forensic casework. arXiv preprint arXiv:1802.09863 (2018).

50. Duffy, K. R., Gurram, N., Peters, K. C., Wellner, G. & Grgicak, C. M. Exploring STR signal in the single- and multicopy number regimes: Deductions from an in silico model of the entire DNA laboratory process. Electrophoresis 38, 855–868 (2017).

51. Hill, C. R., Duewer, D. L., Kline, M. C., Coble, M. D. & Butler, J. M. U.S. population data for 29 autosomal STR loci. Forensic Science International: Genetics 7, e82–e83 (2013).

52. Steffen, C. R., Coble, M. D., Gettings, K. B. & Vallone, P. M. Corrigendum to ‘U.S. population data for 29 autosomal STR loci’ [Forensic Sci. Int. Genet. 7 (2013) e82–e83]. *Forensic Science International: Genetics* **31**, e36–e40 (2017).

53. National Research Council. *The Evaluation of Forensic DNA Evidence*. (National Academy Press, Washington, DC, 1996). doi:10.17226/5141.

54. Tvedebrink, T., Eriksen, P. S., Mogensen, H. S. & Morling, N. Statistical model for degraded DNA samples and adjusted probabilities for allelic drop-out. Forensic Science International: Genetics 6, 97–101 (2012).

55. Vaswani, A. et al. Attention is all you need. in Advances in Neural Information Processing Systems 30 5998–6008 (2017).

56. Balding, D. J. & Nichols, R. A. DNA profile match probability calculation: How to allow for population stratification, relatedness, database selection and single bands. Forensic Science International 64, 125–140 (1994).

57. Teflioudi, C., Gemulla, R. & Mykytiuk, O. LEMP: Fast retrieval of large entries in a matrix product. in Proceedings of the 2015 ACM SIGMOD international conference on management of data 107–122 (ACM, 2015). doi:10.1145/2723372.2747647.

58. Buckleton, J. et al. Re: Riman, et al. Examining performance and likelihood ratios for two like lihood ratio systems using the PROVEDIt dataset. Forensic Science International: Genetics 59, 102709 (2022).

59. Riman, S., Iyer, H. & Vallone, P. M. A response to a correspondence letter by Buckleton et al. on: Riman et al. (2021) Examining performance and likelihood ratios for two likelihood ratio systems using the PROVEDIt dataset, PLoS One 16(9):e0256714. *Forensic Science International: Genetics* **59**, 102710 (2022).

60. Susik, M. & Sbalzarini, I. F. Analysis of the Hamiltonian Monte Carlo genotyping algorithm on PROVEDIt mixtures including a novel precision benchmark. Forensic Science International: Genetics 64, 102840 (2023).

61. Benschop, C. C. G. et al. Fast DNA reports for investigative leads in casework practice: An automated workflow for mixture analysis using database searching based on probabilistic genotyping. Forensic Science International: Synergy 11, 100632 (2025).

